# Spatial origins and clonal evolution of nodal metastasis in primary prostate cancer

**DOI:** 10.64898/2026.12.04.771348

**Authors:** Mengxiao He, Sandy Figiel, Max A Beesley, Jintong Shi, Wencheng Yin, Thineskrishna Anbarasan, Emmanouela Perisynaki, Youssef Arafat, Benjamin Burn, Renuka Teague, Ying Cui, Tom Leslie, J Francisco Lopez, Altan Omer, Richard J Bryant, Srinivasa R. Rao, Jonathan Pansieri, Freddie C Hamdy, Dan J Woodcock, Andrew Erickson, Ruth C Travis, Clare Verrill, Tuomas Mirtti, Ibrahim Kulac, Richard Colling, Karl Smith-Byrne, Ian G Mills, Joakim Lundeberg, Alastair D Lamb

## Abstract

Prostate cancer is multifocal and heterogeneous, and men with identical histological grades and risk groups can exhibit markedly different clinical outcomes^1^. It remains unclear which regions within the prostate give rise to metastases, and whether these can be identified at diagnosis. We used spatial transcriptomics to profile 1,073,209 barcoded regions across 122 sections from ten men, comprising matched diagnostic biopsies, a whole axial prostate section and tumour-bearing lymph nodes. All tissue regions, including epithelial, immune and stromal microenvironment were annotated by consensus pathology. For each patient we inferred copy number alterations (CNA), grouped regions with similar CNA profiles into clones, and built phylogenetic trees linking benign tissue, primary tumour and nodal metastases, which enabled the identification of the metastasising clones. Three copy number events recurred in metastatic clones of all ten patients, including 8p loss, 16p and 17q gain, and individual clones traversed Gleason grade groupings. Across 33 lymph nodes we observed both monoclonal and polyclonal seeding and subclonal evolution, with nodal metastases retaining prostate epithelial markers as well as displaying modified expression within the new environment. FOLH1 RNA expression was variable in established nodal clones, which could have implications for PSMA-directed therapy. Interestingly, in four patients, the same metastasising clone occupied more than one prostatic quadrant discontinuously, suggesting intra-prostatic seeding. Metastasising clones shared recurrent transcriptional features across subsets of patients, while microenvironmental programmes varied more between regions of a single prostate than between patients. Clonal identity was also recoverable from MRI-targeted diagnostic biopsies, raising the possibility that clones capable of metastasis could be recognised at diagnosis.

## Introduction

Prostate cancer is characterised by its heterogeneous and multifocal nature^1^. Although a majority of men diagnosed with the disease will likely not need treatment^2^, it remains a leading cause of cancer death among men, globally^3^, and those who develop metastatic prostate cancer at any point are far more likely to die from it. Therefore, metastatic progression is an accepted surrogate for survival in prostate cancer research^4,5^. This transition from localised to systemic disease represents a key event in the natural history of prostate cancer. While morphological grading remains the best prognostic tool for disease progression^6^, wide variation in clinical outcomes persists, even amongst identically graded tumours^7^.

Genomic heterogeneity in prostate cancer can be defined by somatic polymorphisms centred on copy number alterations (CNAs), single nucleotide variants (SNVs) and structural variants (SVs)^8–12^. Until recently, descriptions of these mutations were dependent on bulk sequencing studies with computational deconvolution or meticulous laser-capture microdissection^13^ to enable analysis of histologically defined tissue regions. Spatially resolved transcriptomic platforms have emerged as a valuable tool for transcriptome-wide analysis of gene expression *in situ* at near cellular level^14–16^, and can also be used to reliably infer genomic copy number variations^17–19^. These inferred genomic spatial patterns can be harnessed to identify clonal somatic events within prostate cancer and permit comprehensive observation of clonal phylogenetics from archival surgical material, with the potential to transform our use of somatic genetics to aid clinical management^20^.

Phylogenetic studies of lethal prostate cancer have shown that metastases often arise from a dominant lineage, with evidence of polyclonal seeding and metastasis-to-metastasis spread^9,10,12^. The metastatic lineage can originate from a small, non-index focus within the primary tumour^21^. However, these studies largely relied on bulk sequencing of post-mortem or treatment-exposed tissue and could not spatially locate metastasising clones within the untreated prostate. We previously showed that CNAs inferred from spatial transcriptomics can resolve clonal structure across whole prostate sections^18^, but that study did not include matched metastases or diagnostic biopsies. It therefore remains unclear, at spatial resolution, where metastasising clones sit within the primary tumour, whether they respect Gleason grade boundaries, how or which clones in the primary seed to lymph nodes, and whether these clones are already present at diagnosis.

In this work we generate fully annotated spatial clonal maps of treatment-naive locally advanced and regional nodal metastatic prostate cancer across more than 1 million regions in ten patients who underwent radical prostatectomy and extended pelvic lymph node dissection. We examine the genomic and peri-tumoural microenvironmental features associated with metastatic clones, identify these clones in diagnostic biopsies, and investigate the polyclonal relationships in nodal metastatic sites, generating hypotheses regarding risk stratification, local treatment effectiveness, and further metastatic spread.

### Comprehensive spatial determination of clonal hierarchies in the prostate

Building on previous work^18^, we sought to define organ-wide clonal hierarchies within the prostate and interrogate those clones which have the capacity to metastasise. To this end, we identified patients recruited to the PROMOTE Study^22,23^ who had both multifocal heterogeneous cancer loci within the prostate as well as lymph node metastatic disease at radical prostatectomy and extended lymph node dissection. We reviewed all tumour-bearing tissue blocks from prostate and lymph nodes and performed spatial profiling on selected blocks, including the mid-gland axial sections of each prostate divided into appropriately sized squares corresponding to the 11mm or 6.5mm capture areas of Visium (Fig. 1a). The ten patients were untreated at the time of surgical tissue removal and representative of high risk localised or locally advanced disease with no evidence of distant metastases on imaging, commonly treated by radical local therapy with the possibility of further multimodal therapy (Fig. 1b; Supplementary Table 1). All patients subsequently received systemic treatment with either androgen deprivation therapy (ADT), androgen receptor targeting agents (ARTA) or chemotherapy, while five patients also underwent salvage radiotherapy. Despite their cM0 status and radical multimodal treatment, in five of the ten patients skeletal metastatic disease was subsequently detected (Fig. 1b, Extended Data Figs. 1-10).

**Fig 1:**
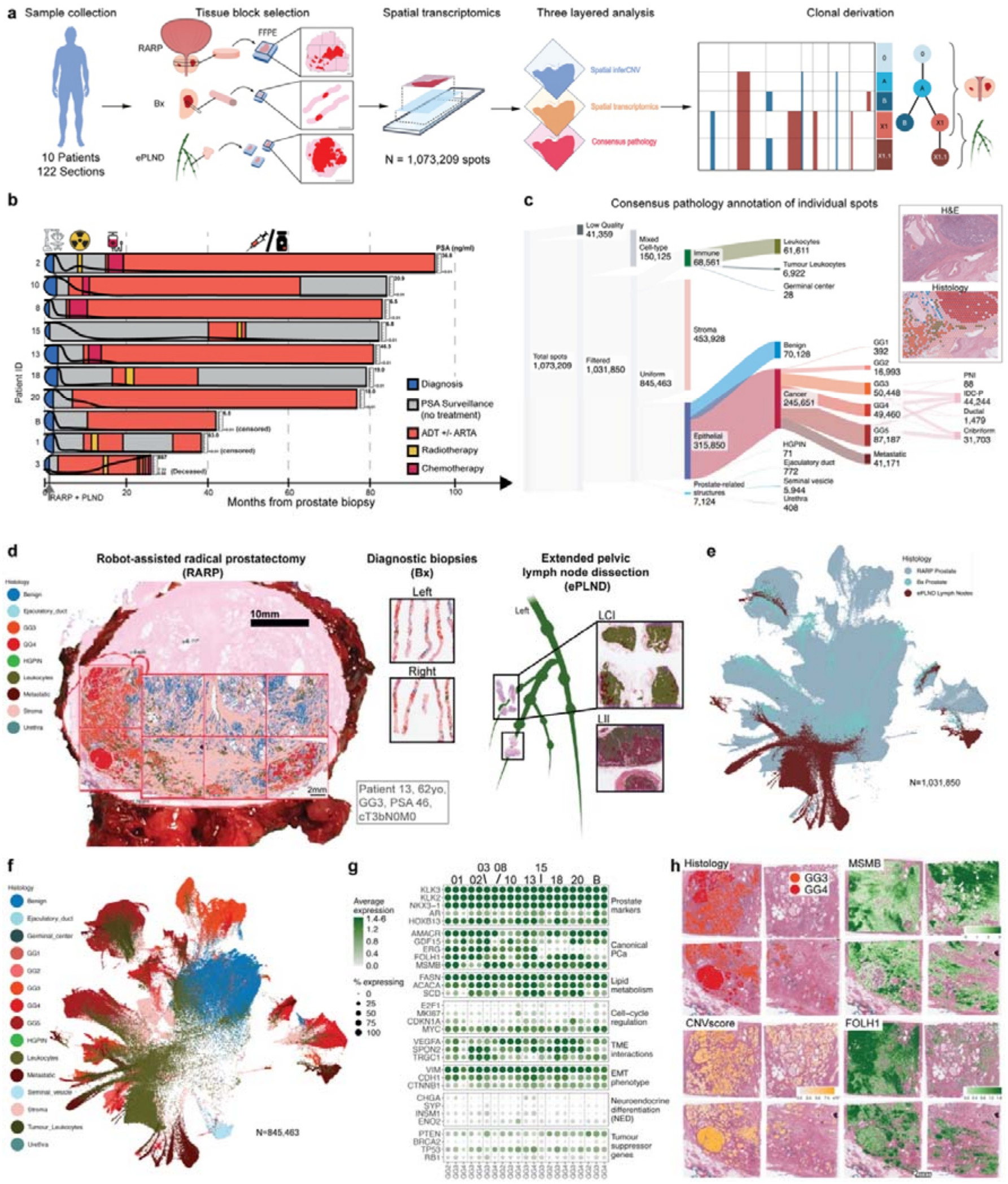
Patient-matched spatial profiling of primary and nodal metastatic prostate cancer. **a**, Study design and experimental workflow. 122 sections from 10 patients, comprising patient-matched mid-gland axial prostate sections, lymph nodes carrying metastatic disease and diagnostic biopsies, were profiled with spatial transcriptomics and annotated histologically followed by copy number inference and clonal reconstruction. **b**, Clinical course of the ten patients from diagnostic biopsy (time 0). Bars show treatment periods, the black line the PSA trajectory; peak PSA and most recently measured PSA are annotated per patient. RARP and ePLND were performed 1-3 months after diagnosis. **c**, Spot level consensus pathology annotation, from all 1,073,231 spots through quality and purity filtering to the final annotation classes. Top right: a representative H&E image and the same area with annotated spots overlaid. **d**, Spot level consensus pathology annotation for patient 13: left, mid-gland axial prostate section divided into 11mm x 11mm squares; middle, Bx; right, ePLND. Scale bar, 10 mm. **e**,**f**, Gene expression profile of all 1,073,231 spots colored by tissue of origin (**e**) and by consensus pathology annotation (**f**). **g**, Expression of key prostate cancer-related genes in spots within GG2-4 tumour regions, split by patient. Lower rows give the Grade Group composition of each patient’s spots. **h**, Spatial distribution in patient 13 of histology (top left), MSMB expression (top right), CNV score (bottom left) and FOLH1 (bottom right). Scale bar, 2 mm. RARP, Robot-Assisted Radical Prostatectomy; Bx, biopsy; ePLND, extended pelvic lymph node dissection; FFPE, formalin-fixed paraffin-embedded; CNV, copy number variation; PSA, prostate-specific antigen; ADT, androgen deprivation therapy; ARTA, androgen receptor targeting agent; GG, International Society of Urological Pathology (ISUP) Gleason ‘grade group’; HGPIN, high grade prostatic intra-epithelial neoplasia; IDC-P, intraductal carcinoma of the prostate; PNI, perineural invasion; PCa, prostate cancer; NED, neuroendocrine differentiation; EMT, epithelial–mesenchymal transition.

We obtained transcriptional information from 1,073,209 barcoded regions (55 μm diameter spots) with a median of 7,928 unique molecular identifiers (UMIs) detected per barcoded spot across 122 sections including diagnostic biopsies, axial whole prostate and lymph nodes (Supplementary Table 2). All spots were reported by at least two specialist histopathologists to ensure consensus histological grading and stringent exclusion of mixed spots (Fig. 1c). This enabled generation of organwide histological maps for each patient (Fig. 1d, Extended Data Figs. 1-10). Uniform manifold approximation and projection (UMAP) of the entire dataset confirmed overlap of tissue types and common histological features including genomically-diploid benign and stromal regions across all patients. There was substantial heterogeneity as expected between spots labelled as cancer, both in the prostate and lymph node sections (Fig. 1e-f).

Discriminating regions containing Gleason pattern 4 (GP4) prostate cancer that is indolent versus GP4 with life-limiting potential is critical in prostate cancer. Expression of key prostate cancer-related genes in GG2-4 cancer (GP4-containing regions) varied between patients on pseudobulk analysis (Fig. 1g) and, notably, varied spatially at different GP4 sites within the same patient (Fig. 1h). This heterogeneity extended across other histological grade groups in all patients (Extended Data Figs. 1-10).

Next we defined the clonal landscape of epithelial regions across all tissue sections for each patient by undertaking a spatial inferCNV analysis to identify areas with similar copy number features. This enabled us to deduce clonal relationships and construct phylogenetic trees representing cancer development in each patient, from benign to malignant regions, including cancer regions that metastasised to regional lymph nodes. For each patient, clone 0 was defined as spots without detectable copy number events. Clones present in both the prostate and lymph nodes were designated X, and subclones found only in lymph nodes were given a numerical suffix. All other clones were confined to the prostate (Fig. 2a-c; Extended Data Figs. 1-10). In patient 13, for example, X1-X3 were present in both the prostate and the lymph nodes, X1.1 and X3.1 only in lymph nodes, and clones A-G only in the prostate (Fig. 2a-f). These clones displayed varying expression of established oncogenes including *MYC & ERG* (Fig. 2b) consistent with previously reported intra-tumoural heterogeneity^1,20,24^. Using these data we created a cross-sectional visualisation of all detected clones (Fig. 2d). In all patients there were clones that represented a subdivision of cancer regions histologically reported as identical Grade Group (Extended Data Figs. 1-10; d panels). Additionally, in six patients individual clones traversed Gleason grade groupings (Fig. 2e, Extended Data Figs. 3-6,8,10) or even cell-type boundaries (Fig. 2e, Extended Data Figs. 1,3,4,6-10). On UMAP of gene expression from all 23,311 epithelial spots in patient 13, spots largely clustered by clone, indicating transcriptional differences between clones defined by copy number (Fig. 2f). Clones X1 and X2 were an exception, with spots distributed across several regions and partially intermixed. In contrast, all lymph node spots clustered together regardless of clone (X1.1 and X3.1 and nodal spots from X1, X2 and X3), suggesting that the nodal environment shapes their gene expression (Extended Data Fig. 6). We validated CNA events using whole-genome sequencing (WGS; patient 10)^23^, confirming major gains and losses in Clone X2 (Fig. 2g).

**Fig 2:**
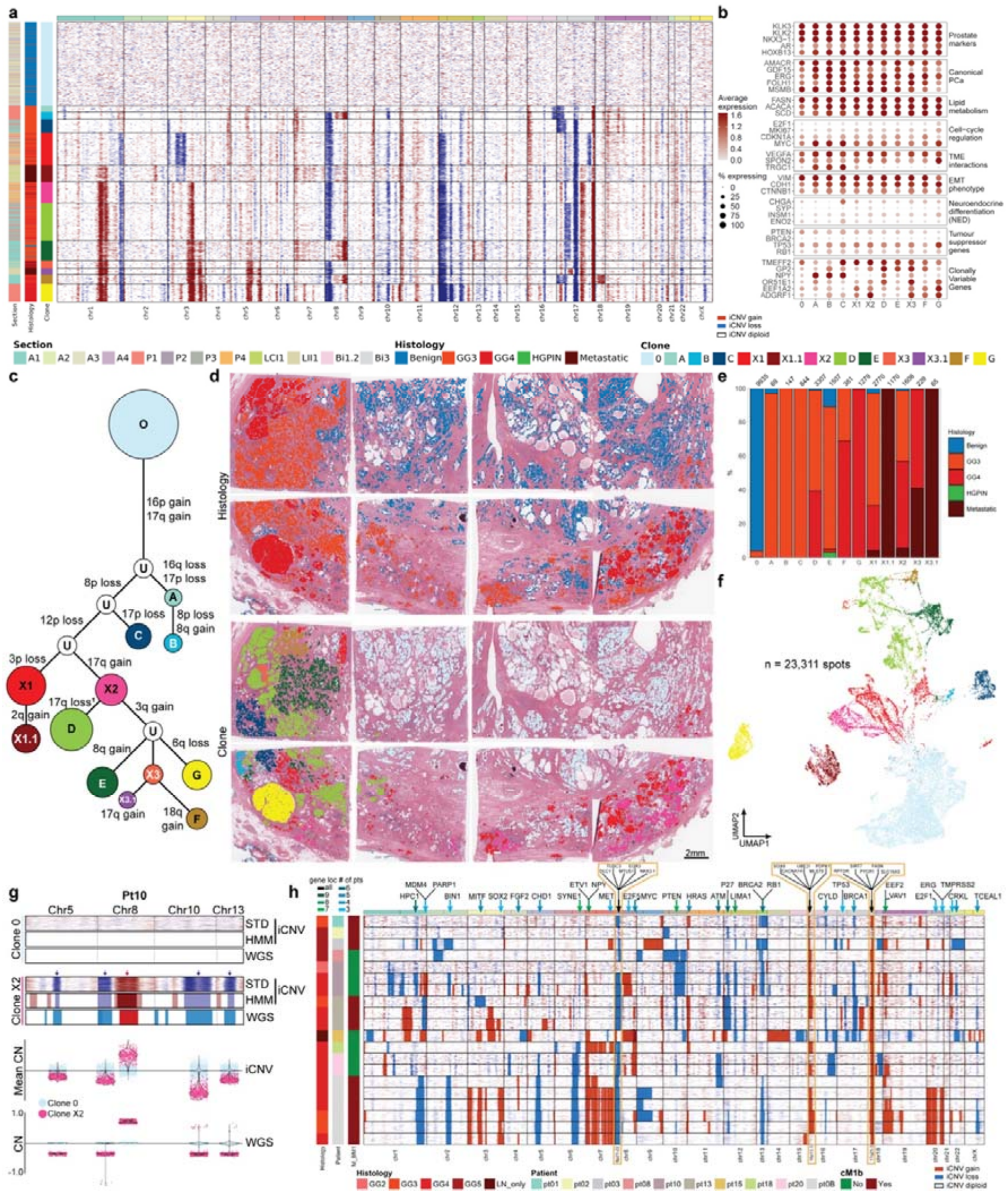
Organ-wide clonal architecture of prostate cancer and common copy number events in nodal metastasizing clones. **a-f**, Clonal architecture of a representative patient (patient 13) with the same colors used consistently across panels for histology and clone. Clone 0 contains spots without detectable copy number events. Clones present in both the prostate and lymph nodes are designated X (X1-X3), and subclones found only in lymph nodes carry a numerical suffix (X1.1, X3.1). All other clones (A-G) are confined to the prostate (a) Genome-wide inferred copy number profiles grouped by clone (Extended Data Fig. 1). Section codes: A1–A4, anterior prostate sections; P1–P4, posterior prostate sections; LCI1, left common iliac lymph node; LII1, left internal iliac lymph node; Bi1.2 and Bi3, diagnostic biopsies. (b) Average expression of selected prostate cancer-related genes by clone. (c) Phylogenetic tree with clone circle area proportional to the number of spots, branch length represent weighted quantity of CNVs and location of key differentiating genomic events. U, unobserved ancestor. (d) Spatial distribution of histology (top) and identified clones (bottom). Scale bar, 2mm.(e) Proportions of histological annotation of spots within each clone, numbers above bars show spot counts. (f) Gene expression of all epithelial spots colored by clone. **g**, WGS validation of key CN events in selected patient (Pt10) showing copy neutral clone 0 and metastasising clone X2 on chromosome 5, 8, 10 and 13. HMM calls were computed from the iCNV profiles. Patient 10 and clones selected based on availability of WGS and clonal prevalence closest to sampling site respectively. **h**, Cohort-wide inferred copy number profile of all identified metastatic clones. Key events marked with arrows, colored by the number of patients in which the event is present, with known oncogenes residing within these areas labeled and a black arrow indicating that the event is exclusive to metastatic clones. iCNV, inferred copy number variation; HMM, hidden markov model; WGS, whole genome sequencing; CN, copy number; HGPIN, high-grade prostatic intraepithelial neoplasia; GG, ISUP Grade Group; LN, lymph node; LCI, left common iliac; LII, left internal iliac; cM1b, subsequent bone metastasis during follow-up (all patients were cM0 at surgery).

**Fig 3:**
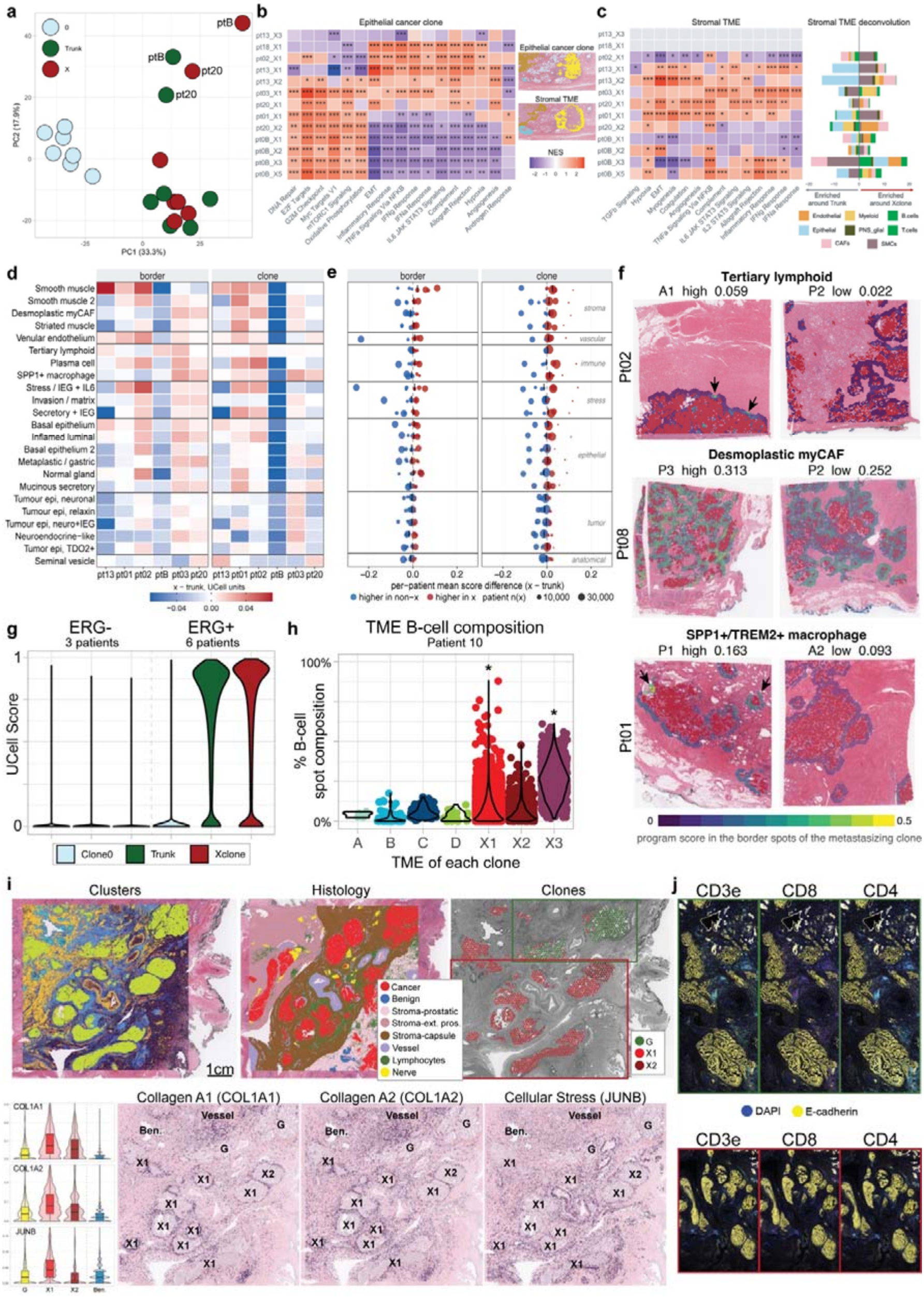
Pathway and meta-programme (MP) activity in metastasising, non-metastasising clones and their tumour microenvironment (TME). **a**, Pseudobulk expression profiles of clones for all patients with intraprostatic X clones >50 spots (n=7). Trunk (green) is the pooled gene expression of all ancestral non metastatic clones. Percentages show the variance explained by each principal component. **b-c**, Gene set enrichment analysis (Hallmark) of X clones versus trunk clones of the same patient, showing the normalised enrichment score (NES) in: (b) epithelial clones (13 X clones from seven patients), (c) stromal TME spots surrounding the epithelial clones (11 X clones from six patients; patient 18 X1 and patient 13 X3 excluded because of too few stromal spots). Right, differences in cell-type proportions estimated by deconvolution (RCTD) between stromal spots surrounding each X clone and the trunk. * p<0.05, ** p<0.01, *** p<0.001 (adjusted, Benjamini-Hochberg); grey, too few stromal spots surrounding the clone. **d**,**e**, Difference in activity of the 23 retained MPs between metastasising (X) and non-metastasising (trunk) clones, split by peri-tumour border and cancer clone compartment. d, Δ per patient and MP. Rows grouped by program class. Red, higher in X; blue, higher in trunk; scale capped at ±0.070. **e**, Same deltas over every contributing patient. Each dot is one patient, sized by its number of X spots. Vertical bar, cohort median; right-hand labels, programme class. **f**, MP activity around X clones in two regions of the same patient. Red spots, metastasising X clone; colour scale, UCell score in that clone’s peri-tumour border spots. Top, MP4 tertiary lymphoid structure (patient 02); middle, MP16 desmoplastic myCAF (patient 01); bottom, MP26 SPP1+/TREM2+ lipid-associated macrophage (patient 08); with section name and mean border score above. Arrows show foci of tertiary lymphoid and macrophage programmes. **g**, ERG expression (UCell score) in Clone 0, trunk and X clones, with patients split into ERG-negative (n=3) and ERG-positive (n=6). **h**, Percentage of B cells per spot, estimated by deconvolution (RCTD) with a scRNAseq reference, in the stromal spots surrounding each clone in patient 10. **i**, Visium HD (10x Genomics) of an X clone region from patient 20, showing clone labelling transferred from Visium V2 section, alongside Seurat clusters and updated histology annotation. Markers of cellular stress (JUNB) and collagen production (COL1A1, COL1A2) are also shown. **j**, Phenocycler (Akoya Biosciences) protein imaging of a consecutive section from patient 20, showing E-cadherin (cancer clones) and T cell markers (CD3e, CD4, CD8).

**Fig 4:**
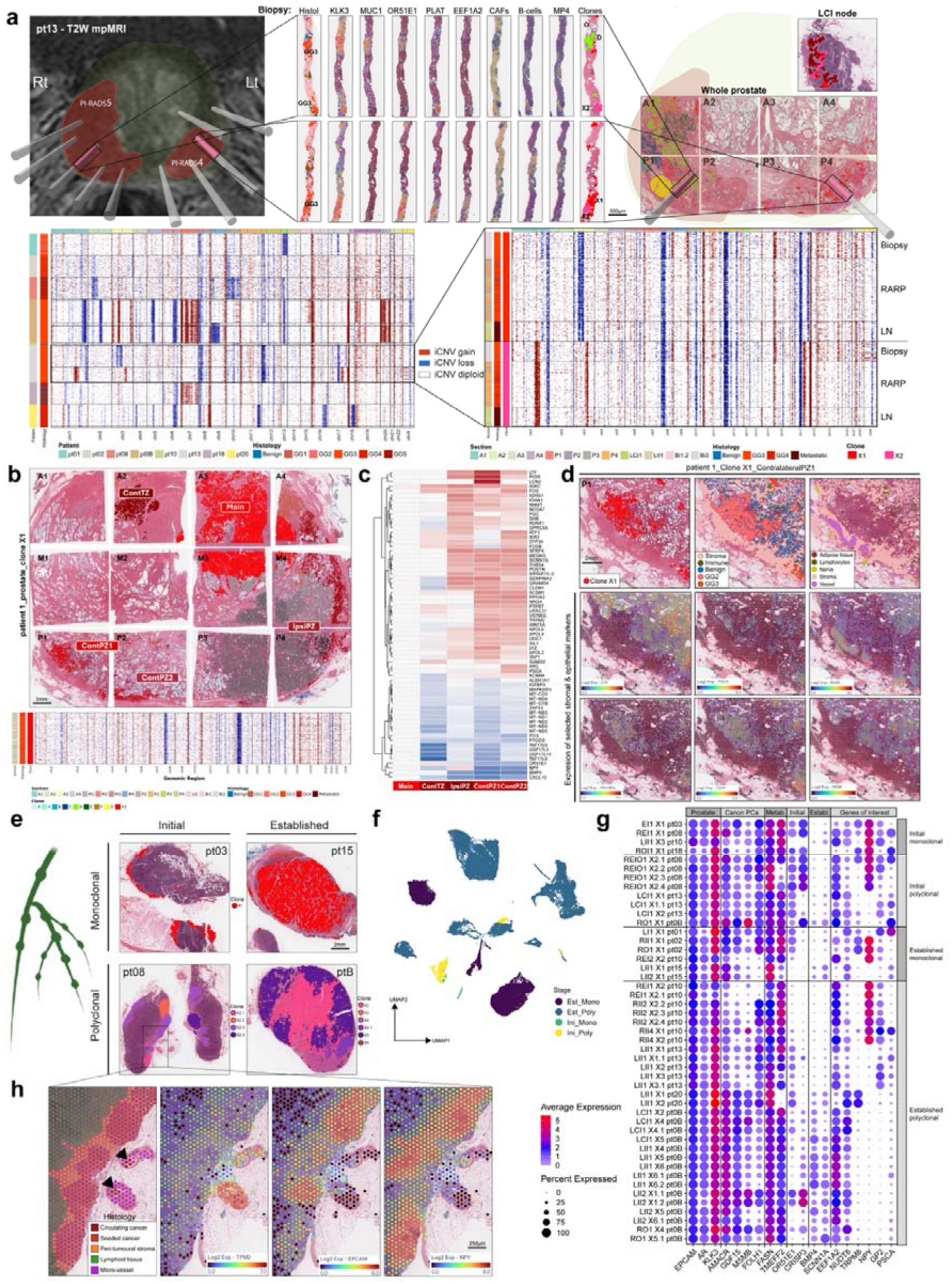
Implications of clonal heterogeneity for clinical prostate cancer management. **a**, Diagnostic biopsies targeting suspicious PI-RADS 4 (left) and PI-RADS 5 (right)regions of mpMRI in patient 13, showing histology, selected genes and clones, alongside the whole prostate and the left common iliac (LCI) lymph node. Bottom, inferCNV heatmap of X1 and X2 spots in biopsies, axial prostate sections and lymph node. **b-c**, Representative patient (patient 01) showing the same X clone in the dominant focus and in smaller sites across distinct anatomical zones of the prostate, spatially (b) and transcriptionally when dividing the same clone by distinct anatomical zone and laterality (c). In a, the inferCNV heatmap of X1 spots is shown below. **d**, Spatial expression of LTF, RGS5, GRAMD4 and CDH1 in the contralateral PZ region of clone X1 (patient 01). Top, X1 and stromal spots. **e-f**, Spectrum of lymph node metastases. (e) Four representative patients (patients 03, 08, 15, and B) demonstrating mono versus polyclonal and initial versus established. Nodal clones were classified as established if they crossed anatomical boundaries within the node, and initial otherwise. (f) UMAP of nodal clone spots coloured by group. **g**, Expression of selected canonical prostate genes, as well as selected genes differentially expressed between groups, in each nodal clone. Dot size shows the percentage of spots expressing each gene; colour shows average expression. **h**, Peri-nodal vessel architecture in a lymph node from patient 08 with tumour foci evident within the vessel (arrows), histology and expression of selected markers (TPM2, EPCAM, NPY). Polyclonal composition of nodes includes differing expression of current molecular markers including FOLH1 (PSMA; Extended Data Fig 13). TZ = transition zone; PZ = peripheral zone; Ipsi = ipsilateral; Contra = contralateral; Ini = initial; Est = established; Mono = monoclonal; Poly = polyclonal; mpMRI = multiparametric magnetic resonance imaging; LCI = left common iliac; EI = external iliac; REI = right external iliac; LII = left internal iliac; ROI/RO = right obturator; REIO = right external iliac obturator; LI = left iliac; RII = right internal iliac; PIRADS = prostate imaging reporting and data system.

### Molecular features of metastasising clones

To elucidate determinant phenotypes we analysed metastatic clones collectively, we first identified copy number events present in multiple clones across multiple patients (Fig. 2h). There were three recurring events common to metastasising clones in all patients: 8p loss (region contains tumour suppressor genes *DLC1* and *CSMD1*), 16p gain (contains inflammation mediating oncogene *GP2*) and 17q gain (contains metabolic regulator *FASN* and oncogene *BIRC5*). Events common to eight or more patients included 1q loss (*HPC1*), 8q gain (*MYC*), 10q loss (*PTEN*), 11q loss (*ATM*), 12p loss (*CDKN1B*),13q loss (*RB1, BRCA2*), 16 loss (*CYLD*), 19p gain (*EEF2*), with additional prostate cancer-linked genes as noted (Fig. 2h).

We next asked whether metastasising clones also shared a transcriptional programme. To aid this analysis, we grouped clones into “trunk” and metastasising “X” clones, with “trunk” composed of the clones positioned between the genomically-diploid Clone 0 and the first X clone. For these analyses only primary tissue was considered, because the nodal environment influences gene expression (Fig. 2e,f). We excluded patient 15, in whom we did not identify X clone spots in the primary tissue, and patient 08, whose trunk comprises only 28 spots. Pseudobulk analysis showed that Clone 0 clustered separately from trunk and X clones in all patients (Fig. 3a). Trunk and X clones from the same patient clustered together, and patients 20 and B separated from the other patients along the second principal component. Across all patients, while Clone 0 was composed of 96.0% benign spots, the histology in the trunk and X clones varied across all Gleason Grade Groups (Supplementary Table 3).

We then compared each X clone with the trunk of the same patient using pathway analysis (Fig. 3b). Patients 08 and 10 were excluded because trunk clones were absent or too small, leaving 13 X clones from seven patients. X clones showed enrichment of recurrent pathways within subsets of clones, with a gradient of expression between two expression profiles. X clones in patients 18, 02 and 13 (X1 and X2) were enriched for EMT and immune-related pathways, including the interferon gamma response, and were mostly depleted for proliferation and metabolic pathways, such as MYC targets and oxidative phosphorylation, and for the androgen response. In contrast, X clones in patients B (four clones), 20 (X2) and 01 were enriched for proliferation pathways, including E2F targets, G2M checkpoint and MYC targets, and were depleted or showed no enrichment for EMT and immune-related pathways. Between these two profiles, X clones in patients 03 and 20 (X1) combined proliferation with enrichment of immune (patient 03) or EMT (patient 20) pathways. X clones from the same patient could share a profile, as in patient B, or differ, as in patient 20, where X1 was enriched and X2 was depleted for EMT.

### Regional organisation of the tumour microenvironment around metastasising clones

Because these epithelial gene-expression differences varied between patients and within patients, we asked whether the tumour microenvironment (TME) also differed around X and trunk clones, using the same pathway analysis on the stromal spots surrounding clones (Fig. 3c). We selected spots histologically annotated as stroma bordering epithelial clones and then filtered to remove overlaps between clones (Extended Data Fig. 11). Patient 18 (X1) and X3 in patient 13 were excluded because too few stromal spots surrounded these clones. We focused on Hallmark pathways reflecting non-epithelial components of the microenvironment, namely fibroblasts and extracellular matrix, smooth muscle, vasculature and immune cells. As in the epithelial compartment, the TME of X clones showed recurrent profiles shared by subsets of clones, which varied along two main axes: stromal remodelling, with enrichment of extracellular matrix, smooth muscle and vascular pathways (EMT, myogenesis, coagulation and angiogenesis), and immune activity, with enrichment of inflammatory and interferon responses. Some X clones were surrounded by a remodelled stroma (patients 13 and 01), others by an immune-rich microenvironment (patient 03) and some by both (patient 20, X1), while the stroma around patient 02 (X1) was depleted for both. TNFα signalling via NF-κB was the most frequently enriched pathway, around eight of the eleven X clones. Cell-type deconvolution of the same stromal spots was broadly consistent with these profiles, with smooth muscle cells enriched around X clones with a remodelled stroma, and myeloid cells or lymphocytes around those with an immune-rich microenvironment. The TME also differed between X clones of the same patient: in patient B, immune pathways were depleted around X1 but enriched around X3 and X5 (Fig. 3c).

To identify transcriptional programmes without relying on predefined gene sets, we next performed consensus non-negative matrix factorisation (NMF), following the approach of Gavish et al.^25^ We combined clone and border spots to identify programmes spanning both compartments and then scored each programme separately in the clone and border compartments. This yielded 28 meta-programmes (MPs), of which 23 were retained after excluding five incoherent programmes (Supplementary Table 4). These were annotated as 5 cancer-cell-intrinsic, 6 glandular/epithelial, 4 stromal, 3 immune, 3 stress/invasion, 1 vascular and 1 anatomical (a seminal-vesicle programme recovered in a single patient) MPs. A total of 18 of these differed consistently between the clone compartment and the border, with the same direction in all eight patients, providing a reproducible architectural signature of the tumour–stroma interface (Extended Data Fig. 11g,i and Supplementary Table 4).

To investigate whether metastasising X clones differed from those without observed metastasis (trunk), we compared MP activity between those two groups within each compartment in six patients. Consistent with the pathway analysis, no MP showed a consistent difference across all patients in either compartment (Fig. 3d,e). An unsupervised biclustering search across all programmes and patient partitions found no grouping exceeding chance, although power was limited with six patients (permutation *P* = 0.26 border, 0.08 clone). This is consistent with a pan-cancer single-cell study in which meta-programs did not primarily reflect genetic subclones but often reflected non-genetic plasticity^25^.

To understand why no consistent difference emerged, we used variance decomposition, which revealed that MPs mainly differ either between patients or between prostate regions of the same patient. This variance was broadly consistent for each MP in both the epithelial clones and the stromal border spots. Once the patient-restricted seminal-vesicle programme was excluded, all five cancer-cell-intrinsic programmes varied more between patients than between regions, occupying the top five positions by this ratio in both compartments (*P* = 3.8 × 10^−5^). In contrast, stromal and immune programmes, including smooth muscle, as well as the normal gland programme, varied predominantly between regions (Extended Data Fig. 11h). This regional organisation of microenvironmental programmes may explain the absence of a consistent difference between X and trunk clones and of reproducible patient-level grouping, since patient-level summaries average over variation that exceeds between-patient differences (Extended Data Fig. 11j), consistent with the differences observed between X clones of the same patient (Fig. 3b,c).

Spatially, these microenvironmental programmes varied markedly between X clone regions of the same prostate. Tertiary lymphoid and *SPP1+/TREM2+* macrophage programmes formed discrete foci at the metastasising-clone border in some regions and were near-absent in others, whereas desmoplastic myCAF activity was distributed along the entire border and varied in intensity rather than presence (Fig. 3f).

Consistent with cancer-cell programmes varying mainly between patients, *ERG* expression was largely a patient-level feature. The *TMPRSS2-ERG* fusion gene, present in roughly half of all prostate cancer cases, places the *ERG* gene under the control of the androgen-responsive *TMPRSS2* promoter region, hence leading to an upregulation of *ERG* mRNA expression^26^. In our dataset, trunk and X epithelial clones were highly positive for *ERG* expression in six of nine patients, whereas Clone 0 was not (Fig. 3g), consistent with the fusion being an early event shared by metastasising clones. In contrast, immune cell composition varied between X clones within the same prostate, as shown in patient B (Fig. 3c). In patient 10, stromal spots around metastasising clones were also substantially enriched for B-cell markers compared to those around clones confined to the prostate (Fig. 3h).

To examine the stroma around X clones at higher resolution, we leveraged high-definition spatial transcriptomics on a region of patient 20, containing mainly X1, together with X2 and the prostate-confined clone G (Fig. 3i). We transferred histological and clonal annotations from the consecutive standard-resolution section, after matching common morphological features (Extended Data Fig. 12). In the stroma surrounding the clones, the collagen genes *COL1A1* and *COL1A2* were most highly expressed around X1, followed by X2, and the stress marker *JUNB* was higher around X1 than around X2, G or benign glands. This is consistent with the enrichment of extracellular matrix pathways around X1 in the stromal analysis (Fig. 3c). Multiplexed protein imaging of a consecutive section showed E-cadherin-positive epithelium matching the X clone area, and focal T cell infiltration (CD3e, CD4 and CD8) in the surrounding stroma (Fig. 3j).

### Detection of metastasising clones in diagnostic biopsies

Previously we showed that standard diagnostic prostate biopsies display clear heterogeneity, both in terms of Gleason Grade but also clonally^20^. Spatial analysis of MRI-targeted biopsies from nine patients broadly displayed the range of clonal heterogeneity expected for each patient (Extended Data Figs. 1-10). As a proof-of-principle, we asked whether an MRI-targeted biopsy could also detect a nodal metastatic X clone within a broader region of non-metastatic cancer tissue. In patient 13 we have seen the interesting conundrum that most of X clone tissue sits within the smaller, non-index lesion, identified as a smaller PI-RADS 4 in the left peripheral zone (Fig. 4a), sampled by the biopsy Bi1.2. The larger PI-RADS 5 on the anatomical right side did contain small areas of X clone tissue, and the distinction between the red (clone X1) and pale-green (clone D) is evident from our analysis. Their copy number profiles matched those of the same clones in the prostatectomy and the left common iliac lymph node (Fig. 4a). Given that both of these regions were reported as GG3, this therefore raises the possibility that we might now be able to differentiate between favourable and unfavourable Gleason Pattern 4 prostate cancer at diagnostic sampling.

### Patterns of metastatic clone progression within the prostate

In response to the observation that the same X clones were present in multiple sites of an individual prostate, we identified patients in whom the same X clone was observed in more than one distinct anatomical quadrant of the prostate, including the peripheral zone (PZ) and the ipsilateral transition zone (TZ), or the contralateral PZ or TZ. Four patients displayed this pattern (patients 01, 10, 13, B; Fig. 4b, Extended Data Figs 1,5,6,10). On differential expression analysis, X clone sub-compartments clustered together when compared to other clones in the prostate (Extended Data Fig. 13). However, when analysing differences within the clone, for example clone X1 in patient 01, the cells located in different anatomical zones from main clone focus displayed distinct expression features, including genes associated with migration and invasion (Fig. 4c, Extended Data Fig. 13). This raises the possibility that some clones acquire properties favouring spread within the prostate before, or in parallel with, spread to lymph nodes, in line with the stepwise spread between metastatic sites described in lethal disease^9^. We also examined the TME around these regions and observed RGS5 expression in the surrounding stroma, a marker of activated pericytes that is upregulated during microvasculature formation (Fig. 4d).

### Defining the lymph node metastatic landscape

By performing a global analysis of all lymph nodes in the cohort, we identified a range of metastatic clonality in regional draining lymph nodes. Across 33 distinct lymph nodes from all ten patients we identified 48 distinct clones which we classified by two criteria. Nodal clones were classified as monoclonal or polyclonal based on whether more than one X clone or subclone was present, and each nodal clone as “established” if it crossed anatomical boundaries within the node, for example crossing from a sinus into a lymphatic follicle, or “initial” otherwise (Fig. 4e, g). The UMAP embedding showed transcriptional heterogeneity within each of the four groups, with initial monoclonal nodal metastases interspersed among the other groups (Fig. 4f). We then assessed gene expression of selected markers to identify common features across all nodal clones as well as distinguishing elements (Fig. 4g). Standard markers of prostate epithelial cells (*EPCAM* and *KLK3*) were present across all clones. This is noteworthy, considering previous suggestions that standard epithelial markers may be lost during metastasis due to epithelial-mesenchymal transition (EMT)^27–29^. At least in this nodal metastatic setting the metastases retained standard prostate epithelial markers. However, there was marked variability of canonical prostate cancer markers (*GDF15, AMACR, MSMB, FOLH1/PSMA*) with a clear reduction of *GDF15* and *AMACR* expression in selected patients across both monoclonal (Patient 18) and polyclonal groups (Patients 10, 13). *MSMB* has been widely demonstrated to be lost in prostate cancer, compared to benign tissue, and its expression decreases with disease progression^30^. However, it was variably retained in selected nodes, including one node in patient B (RO1), whereas it was suppressed in other nodes from the same patient, suggesting that some nodal clones display features of a more differentiated luminal state. *FOLH1* (PSMA) expression was detected in the majority of spots across initial clonal groups, whereas detection was variable in established clones (Fig. 4g) and differed between clones in the same lymph node despite similar *KLK3* expression (Extended Data Fig. 13). This suggests that PSMA may be switched off or downregulated in lymph node metastases.

In trying to identify candidate routes of dissemination, we noted the presence of tumour clusters within peri-nodal vessels in a selected lymph node from patient 08 (REIO1; Fig. 4h). Importantly, we were able to define clonal membership of this tumour cluster (clone X2.1, pink), the same as a nearby clone in the node (Fig. 4e), but distinct from the clones present in the prostatic peri-vascular structures (Clone X1, red; Extended Data Fig. 4). As X2.1 was not detected in the prostate, this raises the possibility that we are observing onward dissemination of a clone that emerged within the lymph nodes, consistent with spread from one lymph node to another.

## Discussion

Unravelling multifocal heterogeneous epithelial cancers is critical to clinical decision-making. By mapping over a million tissue regions across ten patients, we matched primary prostate cancer clones to regional nodal metastases, defined their location within the prostate and showed that metastasising clones can be detected in diagnostic biopsies.

Intra-tumoural heterogeneity is a complex problem in prostate cancer, and the limited ability to spatially resolve molecularly distinct areas of cancer has restricted the development of tools for reliable clinical decision-making. By comprehensively mapping the clonal composition of the prostate, lymph nodes and diagnostic biopsies, we retrospectively identified potentially occult metastasising clones in diagnostic biopsies of localised disease, supporting the possibility that such clones may be recognised at diagnosis (Extended Data Figs. 1-10). Consistent with multi-region whole-genome sequencing^8^, metastasising clones occupied spatially discontinuous regions of the prostate in four patients. This echoes earlier evidence that the phenotype-defining clone does not always arise from the largest or highest-grade lesion^21^, with implications for diagnostic sampling and the effectiveness of focal therapy, which generally assumes that the index lesion drives progression^31^. Metastasising clones shared recurrent copy number events across all patients and transcriptional features across subsets of patients, whereas their microenvironment varied more between regions of the same prostate than between patients. Microenvironment-based biomarkers may therefore need to account for the region sampled.

In lymph nodes, polyclonal seeding and metastasis-to-metastasis spread, previously described in lethal disease^9^, may already be present at diagnosis in treatment-naive patients. PSMA expression also differed between clones within the same lymph node. If confirmed at the protein level, this could affect the sensitivity of PSMA PET staging and efficacy of PSMA-targeted therapy^32^.

Metastasising clones carried recurring features, including *NPY, GP2, PSCA* and *OR51E1* expression, as did their tumour microenvironment, including *RGS5* expression which could form the basis of molecular panels for diagnostic biopsies. As nodal involvement is associated with poor outcome^5^, these clones may include those responsible for lethal disease. Clonal mapping could therefore help distinguish lesions of the same grade with different metastatic potential, and so better inform decisions between surveillance and radical treatment, or indeed escalation with neoadjuvant multimodal therapy. Our spatially defined regions provide a framework for training H&E-based computer vision models to complement conventional Gleason grading (“Gleason plus”). In parallel, our data offer the possibility to train image recognition models to detect features within areas deemed suspicious (PI-RADS 3-5), particularly by broadening to the full spectrum of parameters available within MRI (beyond T2, diffusion and contrast enhancement - “PI-RADS plus”)^33^. Finally, our work offers another non-invasive possibility through blood sampling to identify circulating features of metastatic clones. These two “non-invasive” options perhaps offer the most potential for clinical impact as we move into a new targeted screening era in prostate cancer.

We have offered several candidate markers of lethality, using nodal metastasis as a window into local clonal phenotype. However, while confident in the specificity of observed nodal metastatic clones, we do not have the same confidence in the sensitivity of our data to exclude the possibility of unobserved metastasis^34^. Additionally, no lymph node dissection is perfect, and additional nodal or even distant metastatic burden may have been missed^34^. The negative predictive value of any test arising from this work would need to be rigorously assessed in larger cohorts. Additional limitations are the incomplete orthogonal validation for all copy number events inferred in our CNA analysis, and the use of two-dimensional sections - three-dimensional approaches will be needed to determine with certainty whether regions of the same clone are connected.

In summary, we curated a comprehensive spatial atlas of locally advanced prostate cancer defining a spectrum of intratumoural heterogeneity within the prostate and regional lymph nodes. Our approach defines the spatial origins of primary cancer cells with the potential to metastasise and identifies common features for future identification of lethal clones at diagnosis. Any given tumour draws on a subset of biological processes, shaped by its germline predisposition, mutational ancestry and opportunities provided by the tumour microenvironment. We highlight candidate biological processes to facilitate recognition of potentially lethal tumours at diagnosis and offer targets for risk-stratification to inform clinical decisions and future targeted therapeutic intervention. Finally, our observation on clonal heterogeneity and intra-prostate seeding challenges the dogma that prostate cancer heterogeneity arises due to sporadic independent mutational events, and impacts the rationale for focal therapy.

## METHODS

### Patient cohort & ethics

Samples from ten patients recruited to the PROMOTE study^22^ were analysed. Patients were selected if they were treatment-naive at surgery, had no evidence of skeletal metastases on imaging, and were found to have lymph node metastases at radical prostatectomy with extended pelvic lymph node dissection. Tissue specimens were obtained through needle-core biopsies, radical prostatectomy and extended pelvic lymph-node dissection at the Churchill Hospital, Oxford University Hospitals NHS Foundation Trust. Tissue samples were processed through the routine histopathological diagnostic pathway and formalin-fixed and paraffin-embedded (FFPE). All tumour-bearing tissue blocks were reviewed, and a subset was selected for spatial transcriptomic analysis in consultation with a pathologist with expertise in prostate cancer, to capture relevant tumour and non-tumour regions for spatial transcriptomic analysis.

All participants received appropriate verbal and written information about the study prior to participation, and written informed consent was obtained before enrolment. Patients were recruited under Research Ethics Committee approval no. 18/SC/0103. FFPE tissue samples were accessed under Oxford Radcliffe Biobank ethics approval (Research Ethics Committee approval no. 19/SC/0173). The study complied with all relevant ethical regulations.

Patient clinico-pathological and demographic characteristics are included (Supplementary Table 1). Additionally, Patient B was identified as BRCA1 mutated by clinical genetic testing, the germline status of remaining patients is unknown.

### Spatial transcriptomics

#### 10x Genomics Visium CytAssist Spatial Gene Expression for FFPE

FFPE samples were sectioned at 5μm thickness followed by staining and coverslipping using Sakura Tissue-Tek Prisma Plus and Tissue-Tek Film. After scanning (20X magnification), the slides were decoverslipped by submerging the entire slide in acetone for 3 minutes and then carefully removing the coverslip film. Washing was then carried out by submerging in absolute alcohol followed by three rounds of xylene at one minute each. The decoverslipped sections were then prepared following the Visium Spatial Gene Expression for FFPE-Deparaffinisation, H&E Staining, Imaging & Decrosslinking protocol (Rev C) and then Visium CytAssist Spatial Gene Expression Reagent Kits (Rev D), using 6.5mm or 11mm capture areas. Spatially barcoded cDNA was obtained from each tissue section and libraries were paired-end sequenced on Illumina sequencing instruments (Nextseq 2000 and NovaSeq X Plus) using 100 cycles.

#### 10x Genomics Visium HD FFPE

FFPE samples were sectioned at 5μm thickness and processed according to the manufacturer’s instructions. Sections were prepared, stained and imaged according to the Visium HD FFPE Tissue Preparation Handbook (Rev D). Spatially barcoded cDNA was obtained from each tissue section and libraries were generated according to the Visium HD Spatial Gene Expression User Guide. Sequencing was conducted using 100 cycles on Illumina sequencing instruments (Nextseq 2000 and NovaSeq X Plus).

#### Data pre-processing

Visium V2 FASTQ files were processed with SpaceRanger (version 3.0.1, 10x Genomics) using the 10x Genomics pre-built 2020-A reference (GRCh38, version 32, ensembl 98) and the Visium Human Transcriptome Probe Set v2.0 (10x Genomics). Visium HD data were processed with Space Ranger version X and analysed at Xµm bin resolution.

#### Spatial transcriptomics data processing

Data import was done using Seurat v5.0.3 Read10x_h5, Read10x_Image and Load10x_Spatial. All data were then normalised and scaled using SCTransform (method: glmGamPoi), then RunPCA was performed, as well as FindNeighbors, FindClusters and RunUMAP.

#### Histological annotation

Histological annotation of each spatial spot was performed concurrently by two separate pathologists with expertise in prostate cancer. Annotations were then cross-referenced, and cases of disagreement were reviewed by a third pathologist. Spots without a predominant cell-type (i.e. if no single cell type made up more than 50% of the spot area) were excluded from all downstream analysis. Remaining spots were classified as benign, stroma, lymphocytes, cancer (Grade Group 1-5) or other less common histological/cell-types categories, including ejaculatory duct, urethra, seminal vesicle, high-grade prostatic intraepithelial neoplasia (HGPIN). In some cases, cancer spots were given further detailed annotations, including cribriform, intraductal carcinoma of the prostate (IDC-P), ductal, peri-neural invasion (PNI). These additional annotations were added when identified by the pathologists but were not applied systematically to all cancer spots and should therefore not be considered exhaustive.

### Inference of spatial copy number variation (CNV)

Here we describe the steps required to identify multiple unique cancer clones across different spatial sections within a patient by assessing the CNV profile. Building on our previous work developing SpatialInferCNV (github.com/aerickso/SpatialInferCNV), this approach is also built upon inferCNV (github.com/broadinstitute/infercnv) but does not require the installation of any additional packages. We cover all the steps following count matrix generation, such as reference selection, initial clustering, and the approach to generating final clonal annotations, as well as useful downstream analyses and visualisations. This dataset was generated through the 10x Genomics Visium V2 platform and processed with SpaceRanger (10xgenomics.com/support/software/space-ranger), although our approach is also applicable to other sequencing platforms. This entire pipeline is described in detail, along with code and example datasets, through the SPACEmapX page (github.com/SPACEgroupX/SPACEmapX).

#### inferCNV reference selection

An unsupervised patient-specific reference selection was conducted using inferCNV (Supplementary Fig. 1 - Reference Selection). Firstly, all benign epithelial spots for that patient were analysed using inferCNV without a reference. A kmeans clustering was then conducted on this output data to determine the subset of benign spots with the lowest copy number variation (CNV). After initial testing, the two guiding principles were to make the reference as large as possible with minimal CNV signal. Where a larger reference set is possible but with higher signal, we opt for a smaller set with lower signal. To achieve this, we first developed a method to measure approximate CNV burden, called CNVscore, by calculating a mean of squares on the inferCNV output data. Specifically, the CNV diploid output data was centred to 0 and then squared, making a doublet loss or gain show a score of 1, while a single loss or gain had a score of 0.25. Using this approach, we aimed to find a subset of benign spots with a low CNVscore to be used as the patient reference. The final step was to perform iterative Kmeans clustering (starting at k=2, and increasing in steps of 1) until a k was found for which this condition was true “the total CNVscore of the lowest scoring cluster for this k is lower than the total CNVscore of the lowest scoring cluster for either of the neighbouring 3 k values”. This can be shown through the formula:

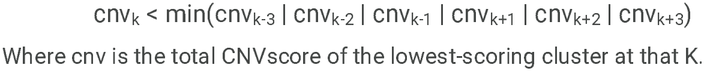

Once this k was found, the cluster with the lowest CNVscore was set as the patient reference from herein. This approach prioritised finding the benign spots with the lowest CNVscore, while also selecting the largest number of spots.

#### Query run

With the reference spots selected, inferCNV was then run on the remainder of the epithelial spots with the Leiden graph-based algorithm for community detection approach enabled (inferCNV::tumor_subcluster_partition_method = “leiden”) to generate initial clustering. This was done separately for each patient to group spots with similar CNV profiles and these clusters formed the basis of the downstream clones for each patient. Default parameters were used for the run, with the only modified parameter being to increase k_nn to 80 for the Leiden clustering due to the large size of the datasets. Further inferCNVs runs were performed to visualise the final clones, these also used default parameters but did not use Leiden clustering and instead used “ward.D2” hierarchical clustering where needed.

#### Clone selection

Following the Leiden clustering, clusters were refined to produce the final clone calls. We used inferCNV heatmaps and spatial clonal plots to determine if two clusters needed to be merged or further divided. For a clone to be a unique clone, it needed to meet two criteria: - Unique CNV profile - ≥10 spots coalesced in each spatial location

Where two clones shared a CNV profile, they were merged regardless of their relative spatial locations. Where appropriate, if a subset of an initial clone had a unique CNV profile and a unique spatial location, then this was extracted and labelled as a unique clone. If any clone had <10 spots on a single section, that clone was automatically removed from that section. Any spots which were excluded were also excluded from all downstream analysis. Overall, the final clones closely matched the clusters formed from the Leiden clustering.

#### Heatmap generation

Once clones were selected, final heatmaps were generated using inferCNV and plotted using ComplexHeatmap (v2.22.0). To improve the visibility of smaller clones, larger clones were downsampled on the heatmap. Clones with less than 50 spots were downsampled relative to the smallest clone size (N_min_) or 50 spots, depending which was largest, following this equation:

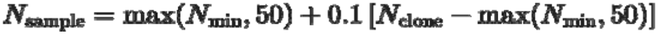

Heatmaps were also generated showing the inferCNV Hidden Markov Model (HMM) output (HMM_transition_prob = 0.1) calculated on a per-clone basis (analysis mode = “samples”) using the final clone calls.

#### Clone tree construction

Once clonal annotations were complete, phylogenetic trees were constructed for each patient. Each clone is shown in a hierarchy with other clones, whereby the size of the circle represents the number of spots in that clone, the length of the line represents the number of CNVs which occurred and the y-axis represents an approximate measure of total CNVs. These plots were constructed manually by assessing the inferCNV heatmaps and determining the most likely temporal ordering that these CNVs occurred.

As with the heatmaps, visibility of smaller clones was improved by downsampling clones with high spot counts. Spot counts were compressed above a reference value set separately for each tree. For tree *j*, the reference value *T⍰* was the spot count of its smallest clone, or 50 spots if the smallest clone had fewer than 50:

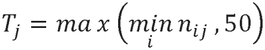

The sampled spot count for clone *i* in tree *j* was then:

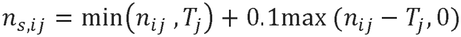

so that clones at or below *T⍰* kept their observed spot count, while for larger clones only 10% of the spots above *T⍰* were added. Circle sizes were defined on an A4 working canvas, on which the tree occupied most of the page, with circle area scaled relative to a reference of 10 cm^2^ per 1,000 sampled spots and converted to a diameter for plotting in Adobe Illustrator:

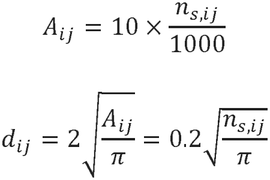

where *n⍰ ⍰* is the number of spatial spots assigned to clone *i* in tree *j, T⍰* is the reference value for tree *j, n⍰,⍰⍰* is the sampled spot count, *A⍰⍰* is the circle area (cm^2^) and *d⍰⍰* is the circle diameter (cm). The completed trees were then placed as panels within the composite figure (assembled on an A2 artboard) and scaled uniformly, so absolute circle sizes differ from those given above but relative circle areas between clones within a tree are preserved.

Branch lengths in the phylogenetic trees reflect the number of copy number (CN) events separating a clone from its parent. For a branch carrying *k* CN events (*k* ≥ 1, as trees were constructed solely from copy number alterations), the branch length *L* (mm) was:

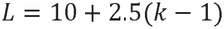

so that one event gave a branch of 10 mm, two events 12.5 mm, three events 15 mm, and so on. *L* was measured from the edge of the parent clone’s circle to the edge of the daughter clone’s circle, so branch length is independent of circle size.

Branches leading to a single daughter clone were drawn vertically. Where a clone gave rise to two daughter clones, the branches were drawn at 45° and 135° from the horizontal. Where it gave rise to three, they were drawn at 45°, 90° and 135°. For angled branches, *L* was measured along the branch, and the end of each branch was positioned relative to its start at the parent circle’s edge as:

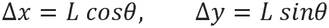

where *k* is the number of CN events on the branch, *L* is the branch length (mm), ϑ is the branch angle from the horizontal (90° = vertically down), and Δ*x* and Δ*y* are the horizontal and vertical offsets (mm) of the end of the branch from its start. As with circle sizes, branch lengths were defined on the A4 working canvas and scaled uniformly when the tree was placed in the composite figure.

Manual tree construction assumed that, once acquired, a copy number gain or loss could not be reversed in isolation, but only as part of a broader “re-gain or loss” - for example a single loss on Chr16p could revert to “diploid” if the hetero-allele 16p arm was duplicated. In this scenario this assumption expects a white-blue-white heatmap sequence to become red-white-red. Having defined clone composition (see previous method section), we assumed that any two clones with shared CN events were related. We allowed that an individual identical CN event, present in separate clones, could occur through convergent evolution (sporadic-arising mutations selected for by a common environment). Where multiple identical events were present in separate clones we assumed an ancestral relationship.

#### Data visualisation and spatial mapping

Analysis was performed in R 4.4.3 with Seurat v.5.0.3 within a custom script. Low quality spots with fewer than 500 features or 1000 counts were removed. No batch correction was conducted. UMAPs, spatial images and all plots unless otherwise stated were generated using ggplot2 or Seurat. Normalized gene expression was used for visualisations throughout. Composite images were generated through comparison to original whole-prostate H&E images.

### Differential gene expression and pathway analysis

#### Pseudobulk aggregation for differential expression

Only primary prostate radical prostatectomy samples were included, because the nodal environment influences gene expression. For each patient, raw counts were summed across spots sharing the same clone within each tissue section, generating one pseudobulk sample per clone and section. Clones were grouped as metastasising X clones, Trunk clones (positioned between Clone 0 and the first X clone) and the genomically-diploid Clone 0. When a patient carried more than one X clone (X1, X2, …), each was compared to the Trunk independently.

#### Differential expression testing (DESeq2)

For each patient, differential expression between each X clone and the Trunk was tested with DESeq2 on the section-level pseudobulk count matrices. The position of sections within the prostate cross-section (described by x and y position) was used as a covariate (design: ~ x + y + clone_section). In the two cases where this was completely confounded, Pt13 X3 and PtB X2, the design was changed to ~ x + clone_section and ~ clone_section respectively. DESeq2 was run with default dispersion estimation and Wald testing. Patient 15 was excluded because no X clone spots were identified in the primary tissue, and patients 08 and 10 because Trunk clones were absent or too small.

#### Principal component analysis of clonal expression states

For each patient, one pseudobulk profile was generated for each clonal state (Clone 0, Trunk and X, with X pooling all spots assigned to any X clone) by summing raw counts across all primary tissue sections. Profiles from all patients were combined into a single gene × sample count matrix and variance-stabilised with DESeq2’s vst() function. Principal component analysis was performed with prcomp() on the 2,000 most variable genes, scaled to unit variance (scale = TRUE), and samples were plotted on PC1 and PC2. Patient 15 was excluded (no X clone in the primary tissue), as was patient 08, whose Trunk profile comprised only 28 spots compared with 22,850 spots in its X clone; when included, patient 08 was a clear anomaly from the rest of the cohort.

#### Curated pathway enrichment analysis of epithelial clones

For each patient, genes were ranked using the Wald statistic from the X-vs-Trunk comparison, or from. GSEA was then performed against the MSigDB Hallmark collection (v2026.1) using fgseaMultilevel, with gene sets restricted to 15-500 genes. A subset of Hallmark pathways relevant to prostate cancer biology was selected for visualisation, covering androgen signalling, cell cycle and proliferation, epithelial–mesenchymal transition, immune and inflammatory signalling, DNA damage and repair, hypoxia, and core metabolic and growth-signalling pathways. Pathway enrichment was quantified using normalised enrichment scores (NES), with positive and negative values indicating enrichment towards the X clone and trunk population, respectively. Statistical significance was defined by an adjusted P-value using Benjamini–Hochberg and visualised as * for <0.05, ** for <0.01 and *** for <0.001. Analysis was performed in R (v4.4.3) using DESeq2 (v1.46.0), fgsea (v1.32.4).

#### Quantification of TME deconvolution using RCTD

Robust Cell Type Decomposition (RCTD, github.com/vigneshshanmug/RCTD) was used to deconvolute the spatial data using a scRNAseq reference dataset of prostate tissue^35^. This calculated the composition of each histologically stromal TME spot as a percentage score for the eight reference cell-types. In keeping with the DEGs analysis comparing X clones to Trunk clones, this deconvolution was visualised through the same comparison. For each cell type, we took the mean deconvolution score per X-clone and minused the mean deconvolution score from the TME of that patients’ trunk clones. This provided a percentage difference in the presence of that cell-type in the TME of the X clone versus the TME of the Trunk clones. This was then visualised as a stacked bar plot showing the delta of each cell-type per X clone.

### Tumour microenvironment (TME) analysis

#### Tumour Microenvironment Distance Calculation

Section P2 from patient 15 was used to determine the distance for peri-tumour-border of cancer clones. Clone G was compared with clone F using FindMarkers (Wilcoxon, positive markers only, Bonferroni-adjusted), separately in clone and in border spots. Genes with adjusted P < 0.05 in the border and a border-specific effect, either log2 fold change below 0.25 in the clone or exceeding it by more than 1, were kept, and 18 epithelial and prostate secretory genes (EPCAM, KRT8/18/19, KLK2/3, ACPP, NKX3-1, TMPRSS2, MSMB, FOLH1, STEAP1, KRT5/14, TP63, SEMG1/2, PIP) were excluded. The remainder were ranked by border specificity, the fitted peak within 600 µm outside the clone relative to the fitted means 700 to 1,000 µm outside and 500 to 1,000 µm inside. The five genes reported (BTG1, CRABP1, SMCHD1, MMP9, SLTM) were curated manually from that ranking. Group summaries were the mean normalised expression and the percentage of spots with at least one count.

#### Radial distance and border rings

Clone G was split with semla DisconnectRegions. Signed radial distance, negative inside the clone, was computed with semla RadialDistance restricted to a 285 to 345 degree sector facing the adjacent stroma. Border rings were built by breadth-first search over the spot lattice. Distance profiles were per-gene generalised additive models (mgcv, cubic regression spline, GCV smoothing) over 1,000 µm either side of the border; ring profiles were ring means.

#### Peri-tumour border spot selection

Clone calls were imported per section and added as spot metadata, with Exclude, Other or 0 labels set to NA. Any connected component of identically labelled spots containing fewer than 5 spots was filtered out using the spatial network from semla.

Border spots were selected separately for each patient, with the same criteria throughout. Clone regions were expanded outwards with semla RegionNeighbors and n_layers = 4, giving four successive layers of nearest-neighbour spots around each clone, each labelled by the clone it adjoins. Spots adjoining more than one clone were flagged ambiguous and left unlabelled.

Two filters were then applied. First, spots carrying a clone call of their own were removed, as were spots whose histology annotation was glandular or epithelial (benign, HGPIN, any Gleason-graded cancer, intraductal carcinoma, urethra and ejaculatory duct, as present in each patient). Second, spots with an RCTD Epithelial proportion of 0.5 or above were removed, using full-mode deconvolution weights normalised to proportions against a prostate single-cell reference (spacexr). The retained spots formed the epithelium-poor peri-tumour border used in all TME or border analyses, each inheriting the label of the clone it adjoins.

#### Curated pathway enrichment analysis of the TME

A similar approach to the epithelial clone analysis was followed to generate the DEGs. The entire pathway dataset from MSigDB (gsea-msigdb.org/gsea/msigdb) was then downloaded and filtered based on their relevance to either the immune or the TME. For the immune, pathways were selected based on these terms: immune-, interferon-, myeloid-, lymphoid-, dendritic-, natural killer (NK)-, T-cell-, B-cell-, leukocyte-, inflammatory-, hypoxia-, or stress-related terms, with gene sets associated with lung, gastric, ovarian, neurological or leukaemic contexts, heat, abnormality, memory, drug responses, or pairwise comparisons (“vs”) excluded. For the TME, pathways were selected based on these terms: fibroblast-, collagen-, fibronectin-, prostate-, hypoxia-, endothelial-, mesenchymal-, epithelial-to-mesenchymal transition (EMT)-, TGF-, stromal-, vascular-, integrin-, extracellular matrix (ECM)-, extracellular-, adhesion-, or neuroepithelium-related terms, with gene sets associated with cardiac, ocular or haematopoietic contexts, interferon or MHC signalling, heat, abnormality, or pairwise comparisons (“vs”) excluded. Pathways were then grouped and expression levels averaged.

#### Quantification of gene expression in the TME using Visium HD

For Fig3i, we quantified expression of COL1A1, COL1A2 and JUNB in the areas surrounding the cancer clones. To do this, we transferred the Visium V2 clonal annotations using a series of image matching affine transformations of the two histological sections obtained from the same FFPE tissue block. For quantification, we used a smaller TME area of 100 um compared to the 400 um described for the Visium V2 TME analyses. Quantification was also only done on the ‘Stroma - capsule’ histological area to minimize the histological variation. The Benign reference area refers to the area surrounding the largest Benign region (seen in the upper left of the Visium HD section). Data is SCT normalised at 8um bins and plotted as 48um bins to achieve resolution closer to Visium V2.

### Transcriptional programme analysis

#### Consensus non-negative matrix factorisation

Each section was subset to spots containing either a clone label or a peri-tumour-border label and then factorised independently at k = 4 to 9 with GeneNMF^36^ over a single set of 5,002 variable genes shared by all sections, since per-section gene selection fragments the resulting programmes. KLK3 and KLK2 were added to that set explicitly, because GeneNMF’s default expression ceiling excludes them. The 2,106 resulting programmes were clustered into 28 meta-programmes (MPs), each capped at 200 genes. Five MPs with negative silhouette width (MP2, MP5, MP9, MP14, MP21) were classified as low-confidence and excluded, leaving 23.

#### Programme scoring and annotation

Every spot was scored for every MP with UCell. MPs were annotated primarily from gene content, with RCTD cell-type correlation used as supporting evidence where its sign was interpretable, and assigned to one of seven classes: stroma, vascular, immune, stress, epithelial, tumour and anatomical. That class order was used throughout the figures.

#### Compartment and clone-status contrasts

Both contrasts were computed as per-patient differences in mean MP score. For architecture, the difference between the clone and border compartments were compared within a patient. For clone status, Δ = x − Trunk within a patient, computed separately in each compartment. A 100 compartment spot threshold was applied. Consistency was summarised as the fraction of contributing patients agreeing on the sign of the difference, with a two-sided exact binomial test against 0.5.

#### Variance decomposition

For each MP and compartment, spot scores were fitted with the nested linear mixed model score ~ clone_status + (1|patient) + (1|patient:section) by restricted maximum likelihood (REML), giving the variance between patients, between sections within a patient (regional), and residual. Clone status is a fixed effect and so has no variance component; the value reported for it is the pseudo-variance b^2^/4 implied by the fitted x minus Trunk coefficient b, that is the variance a two-level split of that effect size would contribute were the arms equal in size. Because the arms are unbalanced, this overstates clone status rather than understating it.

The three structured components were rescaled to 100%, with the residual share of total variance reported alongside, as the residual would otherwise dominate. MPs were ranked by the ratio of patient to regional variance. The anatomical program MP28 was excluded from the top five probability test because it is restricted to a single patient by definition. Concordance of the ranking between compartments was assessed by Spearman correlation over all 23 MPs, using the asymptotic P value.

#### Spatial visualisation

Sections illustrating regional variation were chosen on hotspot fraction, the percentage of a section’s spots above the cohort 90th percentile for that program, rather than on mean fold change, and one program is shown per patient. Maps were drawn with semla over the registered H&E image.

### Spatial proteomics using PhenoCycler

#### Tissue preparation and antibody staining

Spatial proteomic profiling was performed on the same ten-patient cohort, using 11 PhenoCycler tissue preparations, with one patient contributing two. Formalin-fixed paraffin-embedded (FFPE) tissue sections were cut at 5 µm onto positively charged SuperFrost Plus GOLD adhesion slides (Fisher Scientific UK Ltd, catalogue no. 11976299). Immediately after sectioning, slides were baked for 30 min at 60 °C and transferred to the Spatial Proteomics Facility at SciLifeLab for PhenoCycler experiments. Sample preparation and antibody staining were performed using the established FFPE PhenoCycler workflow, as previously described^37^. Before antibody staining, tissue quality, size and positioning were assessed by DAPI staining. Sections were stained with a multiplexed panel of Akoya Biosciences pre-conjugated antibodies. Selected markers from this panel were used in this study to validate spatial transcriptomic findings at the protein level.

#### Imaging and signal acquisition

Multiplexed imaging was performed on the PhenoCycler-Fusion platform at the Spatial Proteomics Facility at SciLifeLab. Whole sections were imaged at 20× magnification, corresponding to a spatial resolution of 0.51 µm/pixel. Imaging was performed over 15 antibody-detection cycles and two blank cycles, with DAPI included in each cycle to facilitate image alignment across cycles. DAPI exposure time was fixed at 2 ms, while exposure times for the Atto550, Cy5/AF647 and AF750 channels were optimised according to the individual marker and sample. Images were acquired and processed using the PhenoCycler-Fusion workflow.

## Data and code availability

All the code used for the analysis and generating the figures can be found in the SPACEmapX page (github.com/SPACEgroupX/SPACEmapX). Sequence data for all prostate samples have been deposited at XXXX under accession number YYYY. Count matrices, high resolution histological images, and additional material are available on ZZZZ.

## Acknowledgements

This work was supported by Cancer Research UK (CRUK), Hanson Trust Research, the John Black Charitable Foundation, the NIHR Oxford Biomedical Research Centre and UCare. The project has also received funding from the European Research Council (ERC) under the European Union’s Horizon 2020 research and innovation programme (grant agreement no. 101021019). The study was also supported by the Swedish Cancer Society, the Swedish Foundation for Strategic Research, AstraZeneca and Science for Life Laboratory. We would like to thank the National Genomics Infrastructure, Sweden, for providing infrastructure support. ADL was supported by a Cancer Research UK Clinician Scientist Fellowship award (C57899/A25812 & RCCASF-Nov24/100001) that also funded WY, RT, YC, AE, MB and YA. FCH, RJB, RC and ADL have received support from the Oxford National Institute for Health Research (NIHR) Biomedical Research Centre Surgical Innovation and Evaluation Theme. SF was funded by the Hanson Trust Research (HJD00160). RC was supported by the UKRI Horizon Europe Guarantee scheme, the ARTICULATE PRO study, PathLAKE, an NDS– MDxHealth grant and the Clarendon Fund. IGM is grateful to the John Black Charitable Foundation for support, and DJW to the Cancer Research UK Oxford Centre. JP was supported by a MS Society Early Career Fellowship. Computation used the Oxford Biomedical Research Computing facility, a joint development between the Wellcome Centre for Human Genetics and the Big Data Institute supported by Health Data Research UK and the NIHR Oxford Biomedical Research Centre. We acknowledge the support of the Oxford Centre for Histopathological Research (OCHRe) and the Oxford Radcliffe Biobank (ORB). The PROMOTE study was supported by a Programme Research Grant by Cancer Research UK (C1380/A18444) and the Oxford NIHR Biomedical Research Centre (BRC) Surgical Innovation and Evaluation Theme. The funders had no role in study design, data collection and analysis, decision to publish, or preparation of the manuscript. The authors wish to thank Dimitrios Doultsinos, Edward O’Neill, Sophia Abusamra, Pinky Kotecha, Oscar Maiques, Chris Hovens, Geoff McIntyre, Niall Corcoran, Grace Hall and Angel Fernandez Sanroman for important critical feedback during group discussions of the project. The authors also thank Charlotte Stadler and Eleanor Roberts, National Spatial Proteomics Unit at SciLifelab for their PhenoCycler expertise. The views expressed are those of the author(s) and not necessarily those of the NHS, the NIHR or the Department of Health.

## Declarations

JL is a board member of Navinci AB. ADL has received educational support from Medtronic, Intuitive Surgical, BXT Accelyon, GlaxoSmithKline, Astellas, Lilly, Astrazenaca and Ipsen. He is a stipendiary BJUI Section Editor for prostate cancer and has received honoraria for reviewing from European Urology and Lancet Oncology. He has also received consulting fees from AlphaSights. His private practice focuses entirely on treating men with prostate cancer and he acknowledges that any academic article written may increase visibility for potential future patients. FCH is member of the UK Policy Advisory Board for Intuitive Surgical and is the stipendiary Editor-in-Chief of BJUI.

