## Extended Data Figs for "Spatial origins and clonal evolution of nodal metastasis in primary prostate cancer"

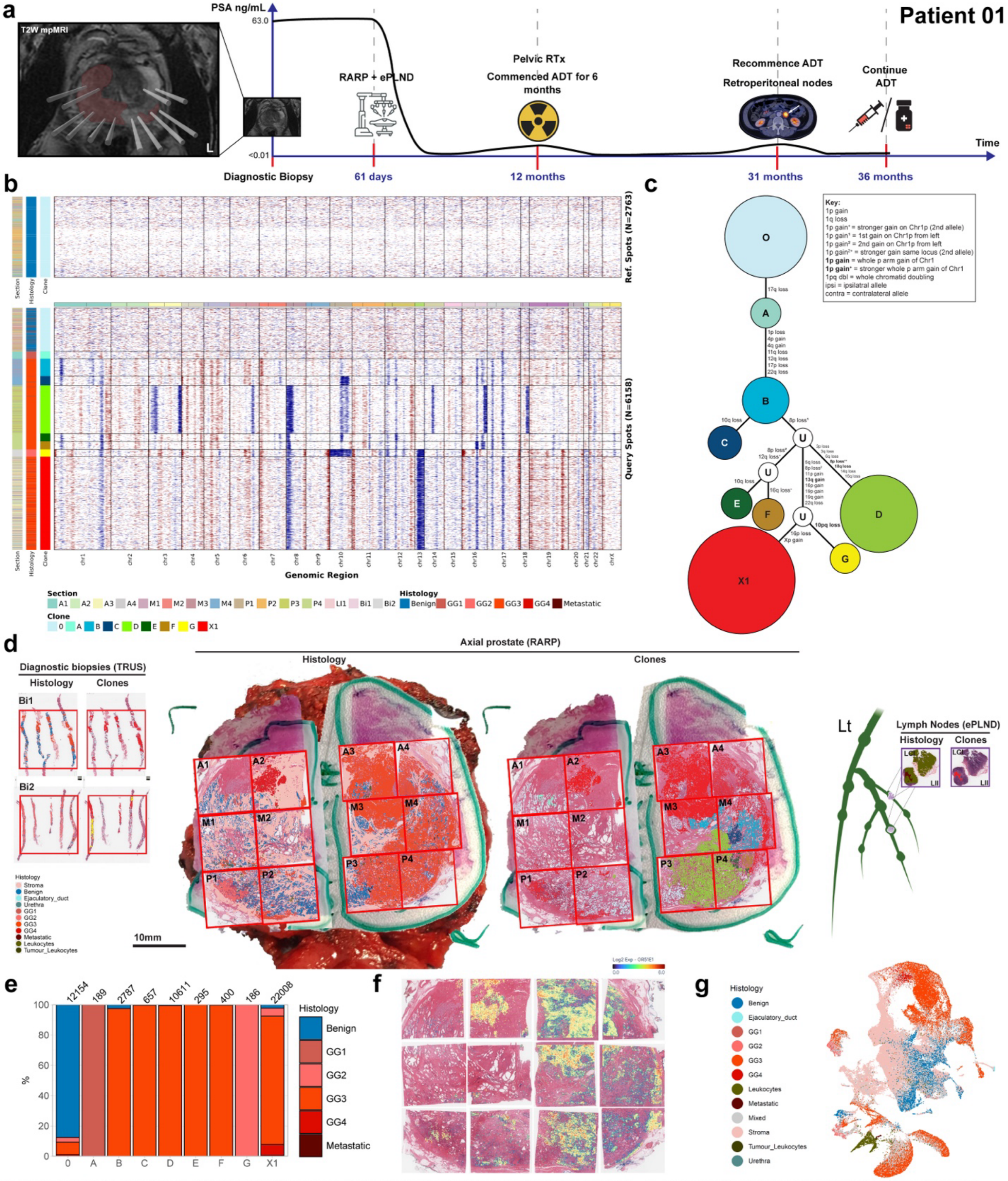


**Extended Data Figure 1. Clonal heirarchies and spatial distribution for patient 01. a**. Summary clinical data and timeline for pt01 (see **Supplementary Table 1**). **b**. SpaceMapX inferCNV heatmap showing clonal grouping of spots based on inferred CNA gains (red) and losses (blue). Clones are ordered from least to most complex. **c**. Clone tree representing relationship between clones. Assumptions are that, once acquired, a CNA is inherited by all daughter cells. Circle size proportional to number of spots, compressed above 50 spots; branch length increases with number of consensus CNAs (**see methods**). **d**. Visual overlay of all spots according to histology (left) and clones (right) for biopsies, prostatectomy and lymph node tissue. **e**. Distribution of clones across histological subtypes. Total spots per clone above column. **f**. Selected spatial expression plot. **g**. Non-spatial mRNA UMAP of all spots for pt01.

RTx = radiotherapy. ADT = androgen deprivation therapy. GG = Gleason Grade Group. Bi = biopsy. A = anterior. M = middle. P = posterior. Chr = chromosome. TRUS = transurethral ultrasound biopsy of the prostate. RARP = robot-assisted radical prostatectomy. ePLND = extended pelvic lymph node disection. LCI = left common iliac. LII = left internal iliac.

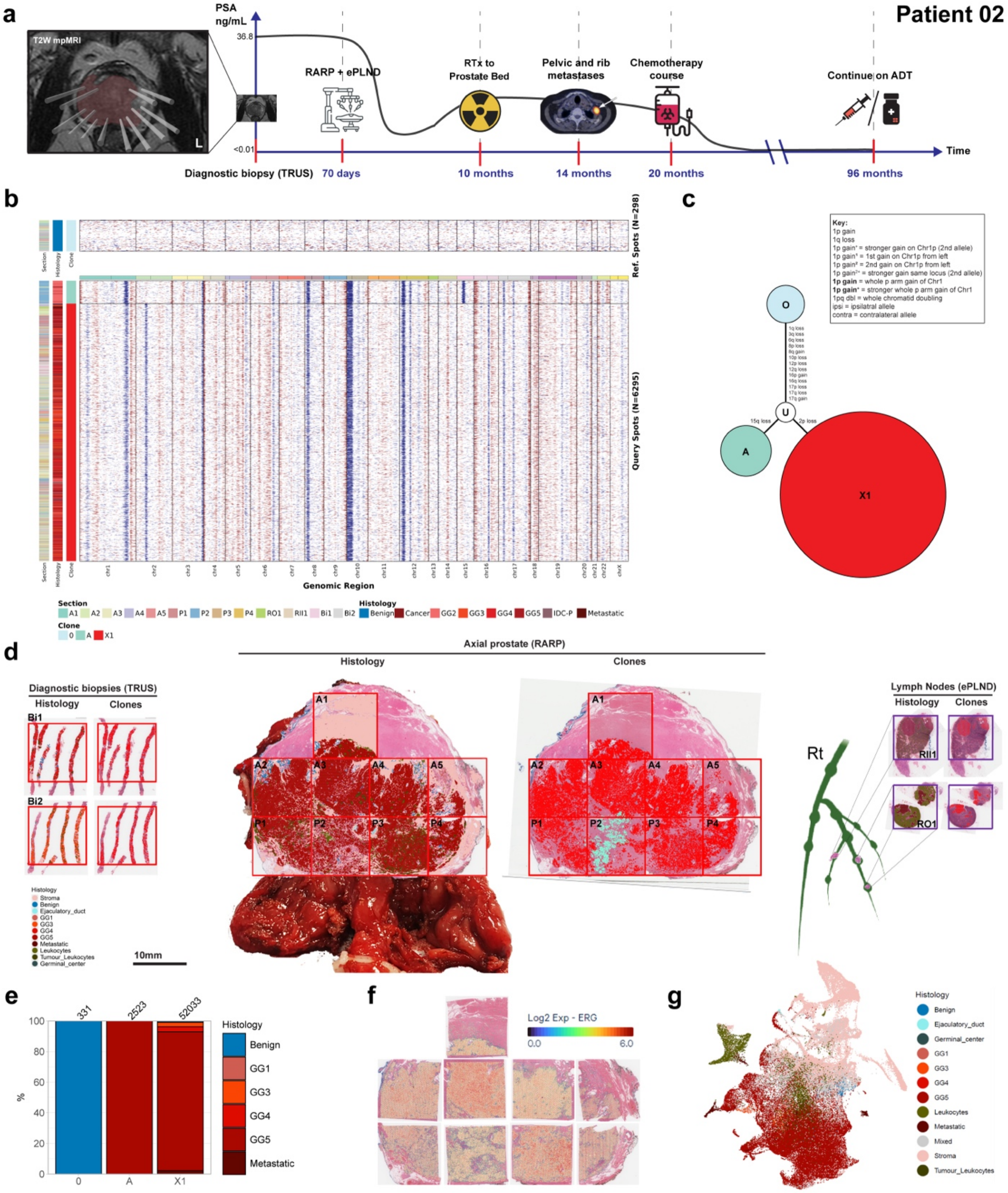


**Extended Data Figure 2. Clonal heirarchies and spatial distribution for patient 02. a**. Summary clinical data and timeline for pt02 (see **Supplementary Table 1**). **b**. SpaceMapX inferCNV heatmap showing clonal grouping of spots based on inferred CNA gains (red) and losses (blue). Clones are ordered from least to most complex. **c**. Clone tree representing relationship between clones. Assumptions are that, once acquired, a CNA is inherited by all daughter cells. Circle size proportional to number of spots, compressed above 50 spots; branch length increases with number of consensus CNAs (**see methods**). **d**. Visual overlay of all spots according to histology (left) and clones (right) for biopsies, prostatectomy and lymph node tissue. **e**. Distribution of clones across histological subtypes. Total spots per clone above column. **f**. Selected spatial expression plot. **g**. Non-spatial mRNA UMAP of all spots for pt02. TRUS = transurethral ultrasound biopsy of prostate. RARP = robot-assisted radical prostatectomy. ePLND = extended pelvic lymph node disection. RTx = radiotherapy. ADT =androgen deprivation therapy. GG = Gleason Grade Group. Bi = biopsy. A = anterior. M = middle. P = posterior. Chr = chromosome. RII = right internal iliac. RO = right obturator.

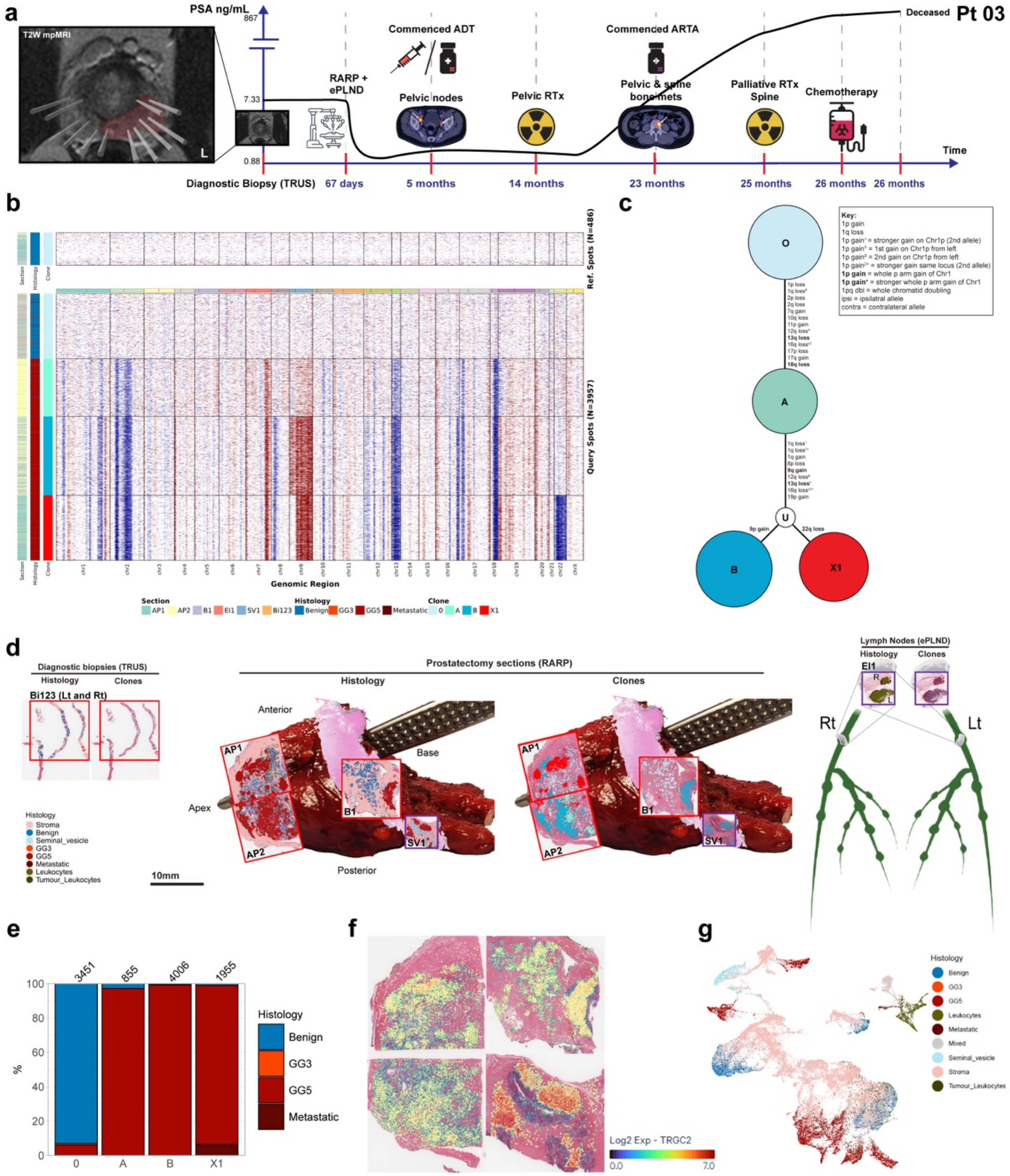


**Extended Data Figure 3. Clonal heirarchies and spatial distribution for patient 03. a**. Summary clinical data and timeline for pt03 (see **Supplementary Table 1**). **b**. SpaceMapX inferCNV heatmap showing clonal grouping of spots based on inferred CNA gains (red) and losses (blue). Clones are ordered from least to most complex. **c**. Clone tree representing relationship between clones. Assumptions are that, once acquired, a CNA is inherited by all daughter cells. Circle size proportional to number of spots, compressed above 50 spots; branch length increases with number of consensus CNAs (**see methods**). **d**. Visual overlay of all spots according to histology (left) and clones (right) for biopsies, prostatectomy and lymph node tissue. **e**. Distribution of clones across histological subtypes. Total spots per clone above column. **f**. Selected spatial expression plot. **g**. Non-spatial mRNA UMAP of all spots for pt03.

RARP = robot-assisted radical prostatectomy. ePLND = extended pelvic lymph node disection. TRUS = transurethral ultrasound biopsy of the prostate. ADT = androgen deprivation therapy. ARTA = androgen receptor targetting agent. RTx = radiotherapy. GG = Gleason Grade Group. Bi = biopsy. AP = apex. B = base. SV = seminal vesicle. Chr = chromosome. EI = external iliac.

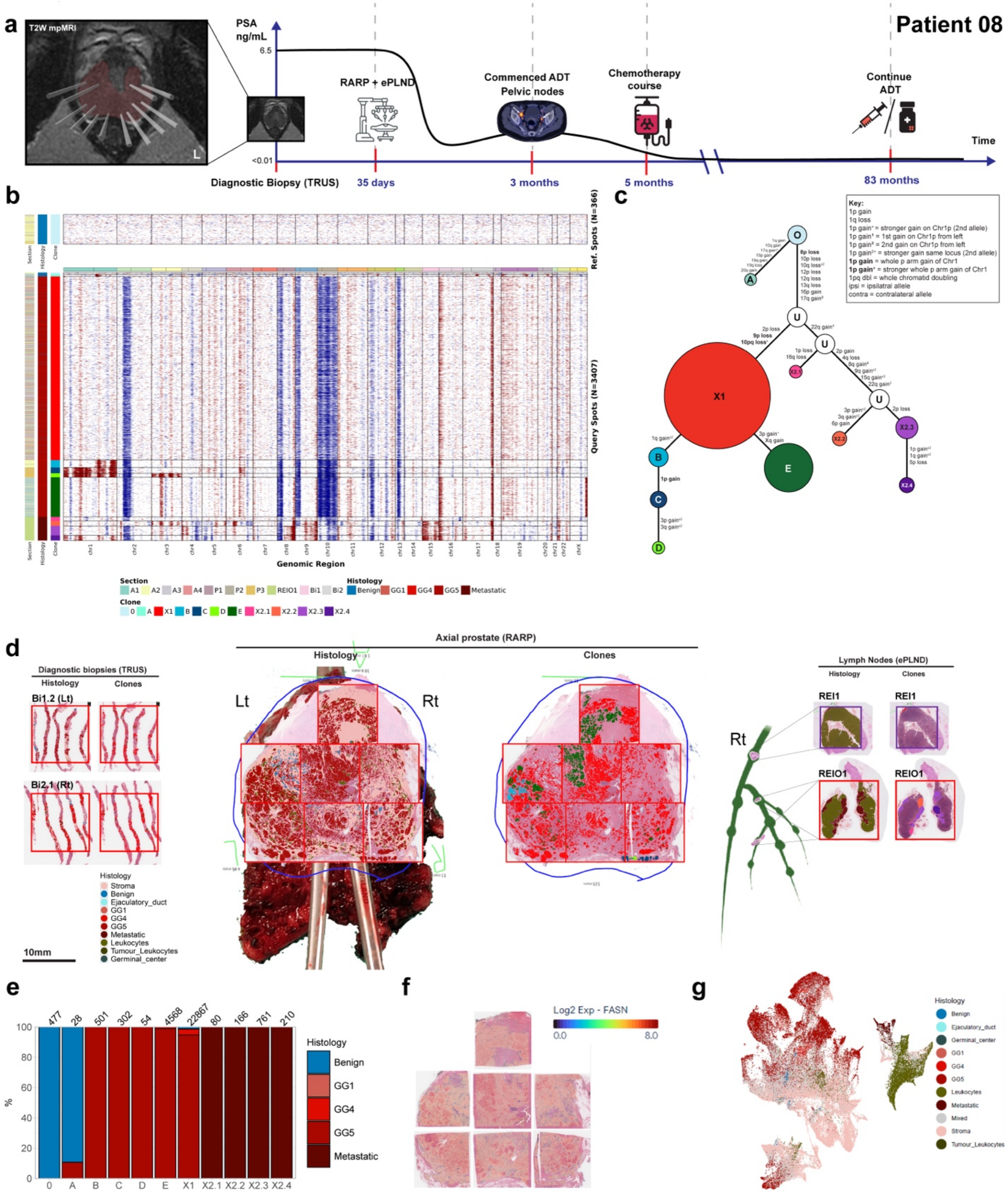



**Extended Data Figure 4. Clonal heirarchies and spatial distribution for patient 08. a**. Summary clinical data and timeline for pt08 (see **Supplementary Table 1**). **b**. SpaceMapX inferCNV heatmap showing clonal grouping of spots based on inferred CNA gains (red) and losses (blue). Clones are ordered from least to most complex. **c**. Clone tree representing relationship between clones. Assumptions are that, once acquired, a CNA is inherited by all daughter cells. Circle size proportional to number of spots, compressed above 50 spots; branch length increases with number of consensus CNAs (**see methods**). **d**. Visual overlay of all spots according to histology (left) and clones (right) for biopsies, prostatectomy and lymph node tissue. **e**. Distribution of clones across histological subtypes. Total spots per clone above column. **f**. Selected spatial expression plot. **g**. Non-spatial mRNA UMAP of all spots for pt08. RARP = robot-assisted radical prostatectomy. ePLND = extended pelvic lymph node disection. TRUS = transurethral ultrasound biopsy of the prostate. ADT = androgen deprivation therapy. GG = Gleason Grade Group. Bi = biopsy. A = anterior. P = posterior. Chr = chromosome. REI = right external iliac. REIO = right external iliac & obturator.

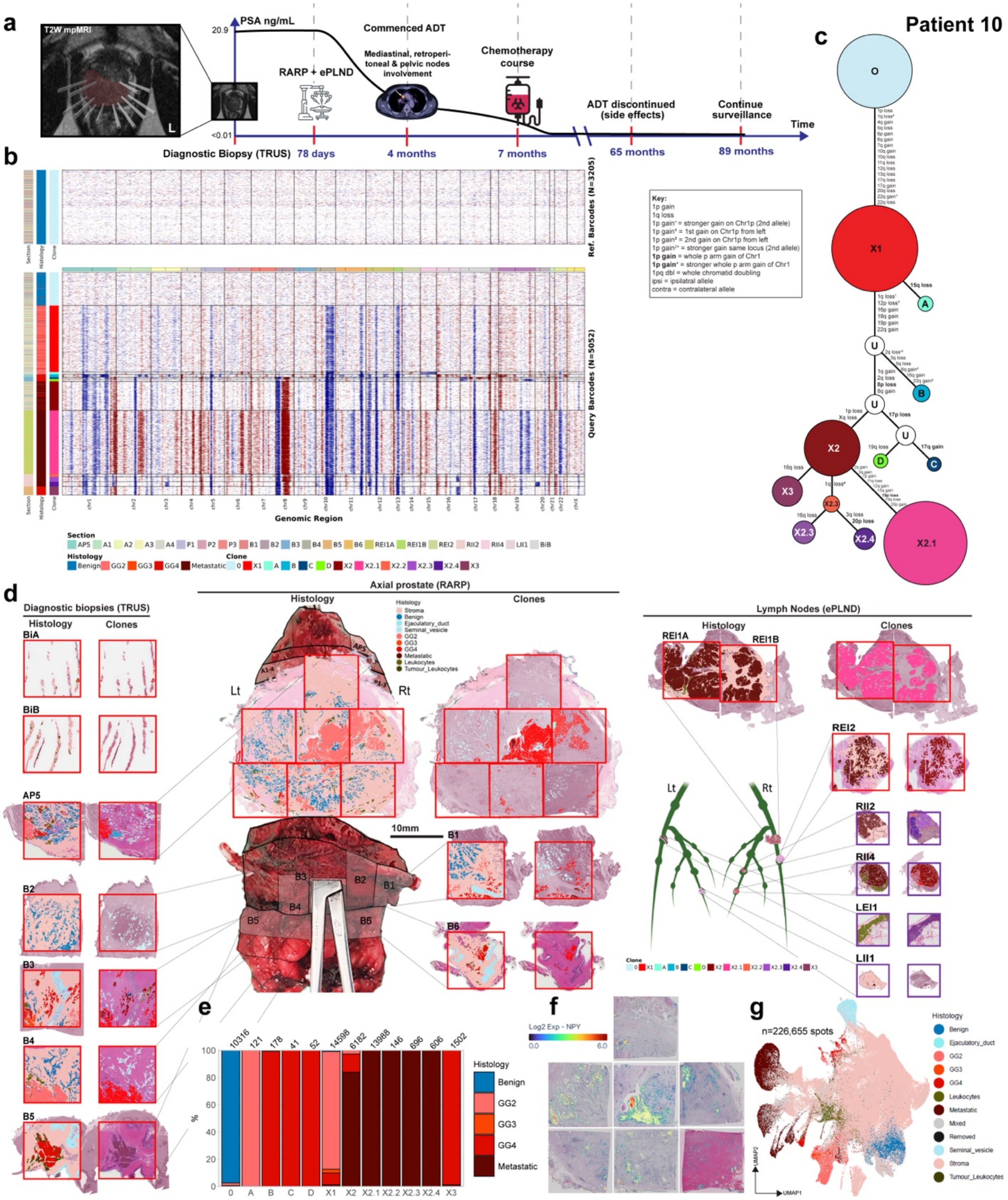


**Extended Data Figure 5. Clonal heirarchies and spatial distribution for patient 10.** **a**. Summary clinical data and timeline for patient 10 (see **Extended Data Table 2** for more detail). **b**. SpaceMapX inferCNV heatmap (https://github.com/SPACEgroupX) showing clonal grouping of spots based on inferred copy number gains (red) and losses (blue). Clones are ordered from least to most complex. **c**. Clone tree construction to represent relationship between clones. Assumptions are that, once acquired, a CNA is inherited by all daughter cells. Circle size proportional to number of spots. Branch length proportional to number of consensus CNAs (see **methods**). **d**. Visual overlay of all spots according histology (left) and clones (right) for biopsies, prostatectomy and lymph node tissue. **e**. Distribution of clones across histological subtypes. Total spots per clone atop column. **f**. Selected mRNA spatial plot. **g**. Non-spatial mRNA UMAP of all spots for pt10.
GG = Gleason Grade Group. Bi = biopsy. A = anterior. M = middle. P = posterior. Chr = chromosome. TRUS = transurethral ultrasound biopsy of the prostate. RARP = robot-assisted radical prostatectomy. ePLND = extended pelvic lymph node disection. LCI = left common iliac. LII = left internal iliac

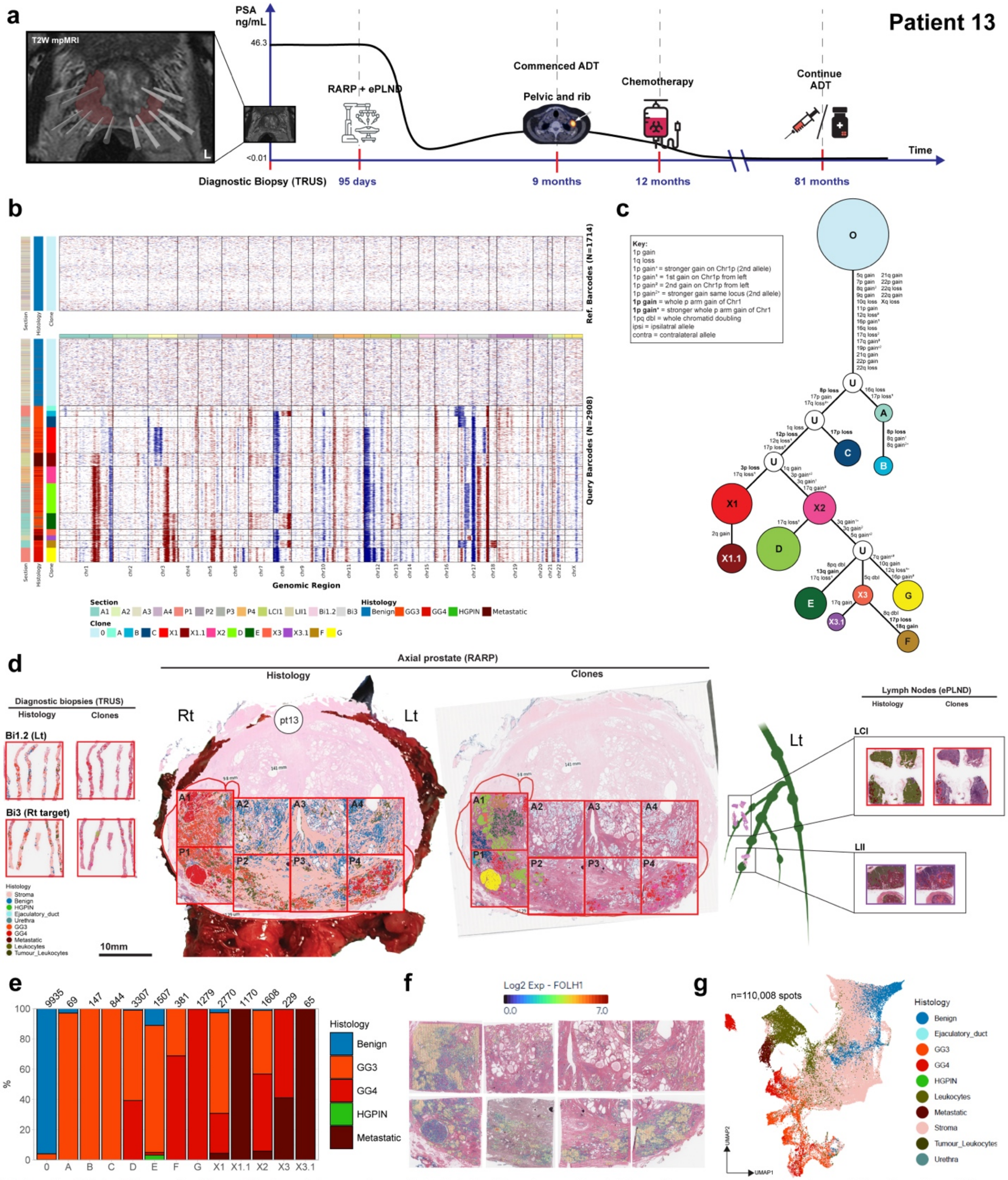


**Extended Data Figure 6. Clonal heirarchies and spatial distribution for patient 13. a**. Summary clinical data and timeline for pt13 (see **Supplementary Table 1**). **b**. SpaceMapX inferCNV heatmap showing clonal grouping of spots based on inferred CNA gains (red) and losses (blue). Clones are ordered from least to most complex. **c**. Clone tree representing relationship between clones. Assumptions are that, once acquired, a CNA is inherited by all daughter cells. Circle size proportional to number of spots, compressed above 50 spots; branch length increases with number of consensus CNAs (**see methods**). **d**. Visual overlay of all spots according to histology (left) and clones (right) for biopsies, prostatectomy and lymph node tissue. **e**. Distribution of clones across histological subtypes. Total spots per clone above column. **f**. Selected spatial expression plot. **g**. Non-spatial mRNA UMAP of all spots for pt13.

RARP = robot-assisted radical prostatectomy. ePLND = extended pelvic lymph node disection. TRUS = transurethral ultrasound biopsy of the prostate. ADT = androgen deprivation therapy. GG = Gleason Grade Group. HGPIN = high grade prostatic intra-epithelial neoplasia. Bi = biopsy. A = anterior. P = posterior. Chr = chromosome. LCI = Left common iliac. LII = left internal iliac

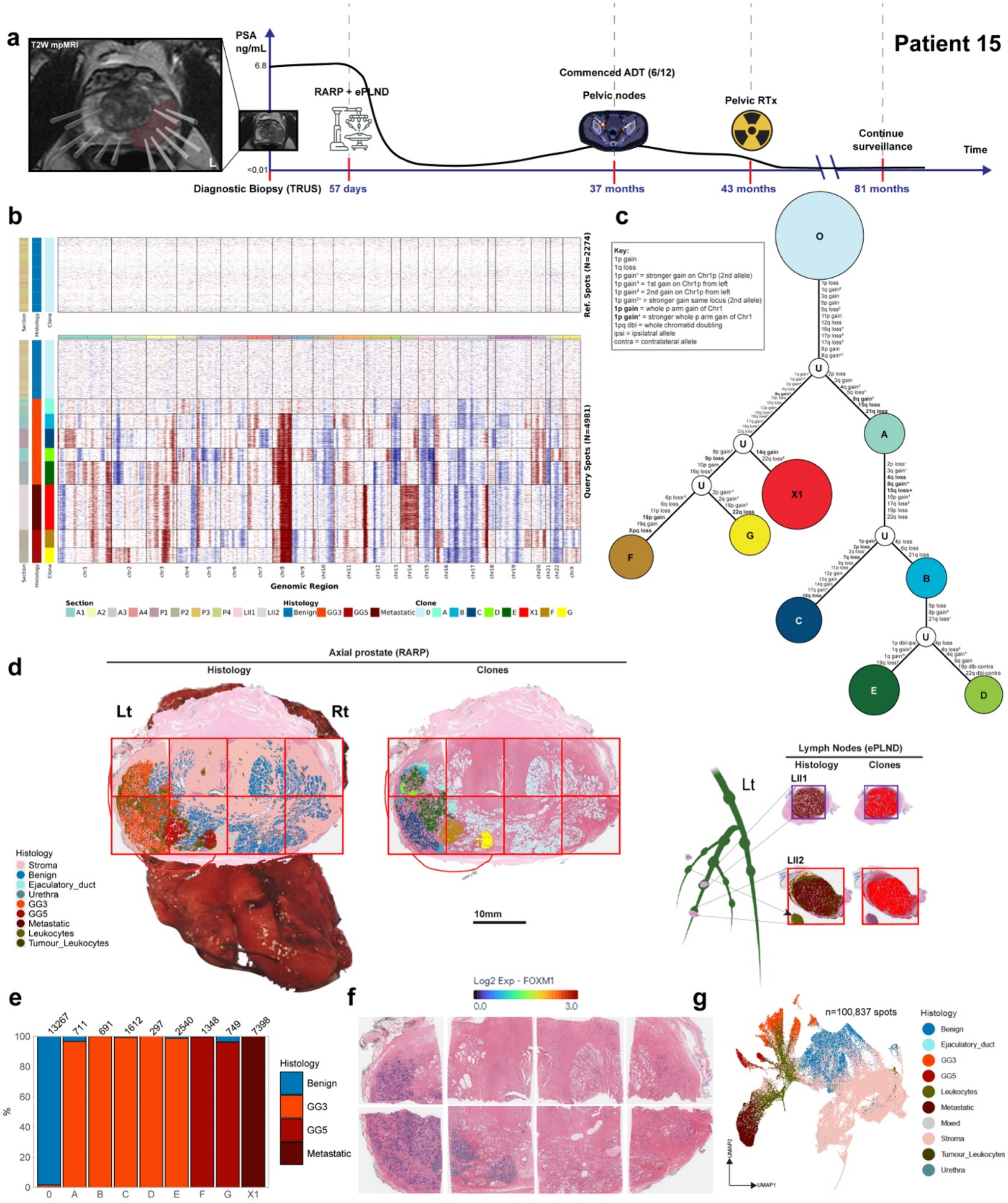


**Extended Data Figure 7. Clonal heirarchies and spatial distribution for patient 15. a**. Summary clinical data and timeline for pt15 (see **Supplementary Table 1**). **b**. SpaceMapX inferCNV heatmap showing clonal grouping of spots based on inferred CNA gains (red) and losses (blue). Clones are ordered from least to most complex. **c**. Clone tree representing relationship between clones. Assumptions are that, once acquired, a CNA is inherited by all daughter cells. Circle size proportional to number of spots, compressed above 50 spots; branch length increases with number of consensus CNAs (**see methods**). **d**. Visual overlay of all spots according to histology (left) and clones (right) for biopsies, prostatectomy and lymph node tissue. **e**. Distribution of clones across histological subtypes. Total spots per clone above column. **f**. Selected spatial expression plot. **g**. Non-spatial mRNA UMAP of all spots for pt15. RARP = robot-assisted radical prostatectomy. ePLND = extended pelvic lymph node disection. TRUS = transurethral ultrasound biopsy of the prostate. ADT = androgen deprivation therapy. GG = Gleason Grade Group. Bi = biopsy. A = anterior. M = middle. P = posterior. Chr = chromosome. LCI = left common iliac. LII = left internal iliac

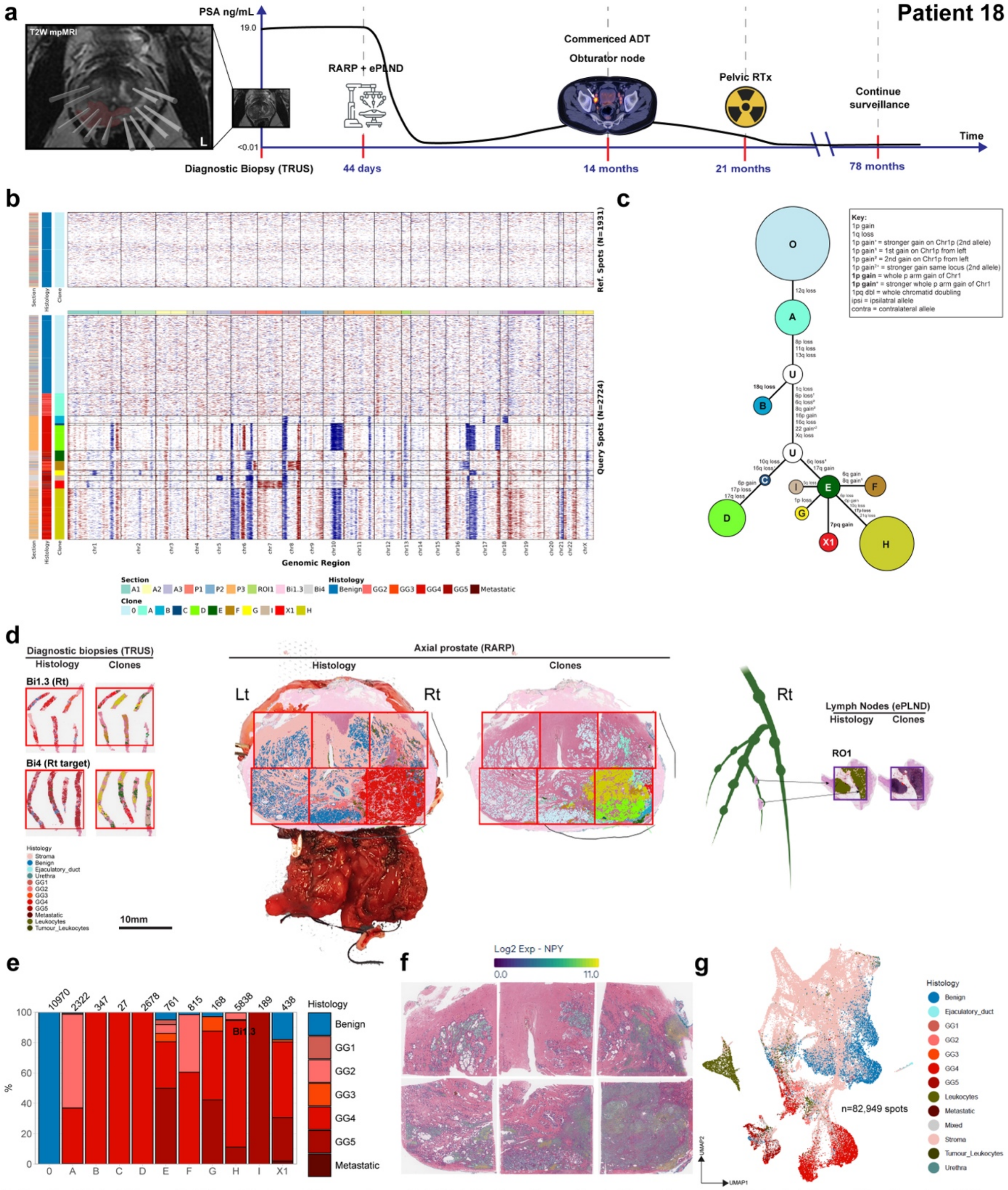


**Extended Data Figure 8. Clonal heirarchies and spatial distribution for patient 18. a**. Summary clinical data and timeline for pt18 (see **Supplementary Table 1**). **b**. SpaceMapX inferCNV heatmap showing clonal grouping of spots based on inferred CNA gains (red) and losses (blue). Clones are ordered from least to most complex. **c**. Clone tree representing relationship between clones. Assumptions are that, once acquired, a CNA is inherited by all daughter cells. Circle size proportional to number of spots, compressed above 50 spots; branch length increases with number of consensus CNAs (**see methods**). **d**. Visual overlay of all spots according to histology (left) and clones (right) for biopsies, prostatectomy and lymph node tissue. **e**. Distribution of clones across histological subtypes. Total spots per clone above column. **f**. Selected spatial expression plot. **g**. Non-spatial mRNA UMAP of all spots for pt18. RARP = robot-assisted radical prostatectomy. ePLND = extended pelvic lymph node disection. TRUS = transurethral ultrasound biopsy of the prostate. ADT = androgen deprivation therapy. GG = Gleason Grade Group. Bi = biopsy. A = anterior. P = posterior. Chr = chromosome. RO1 = Right obturator

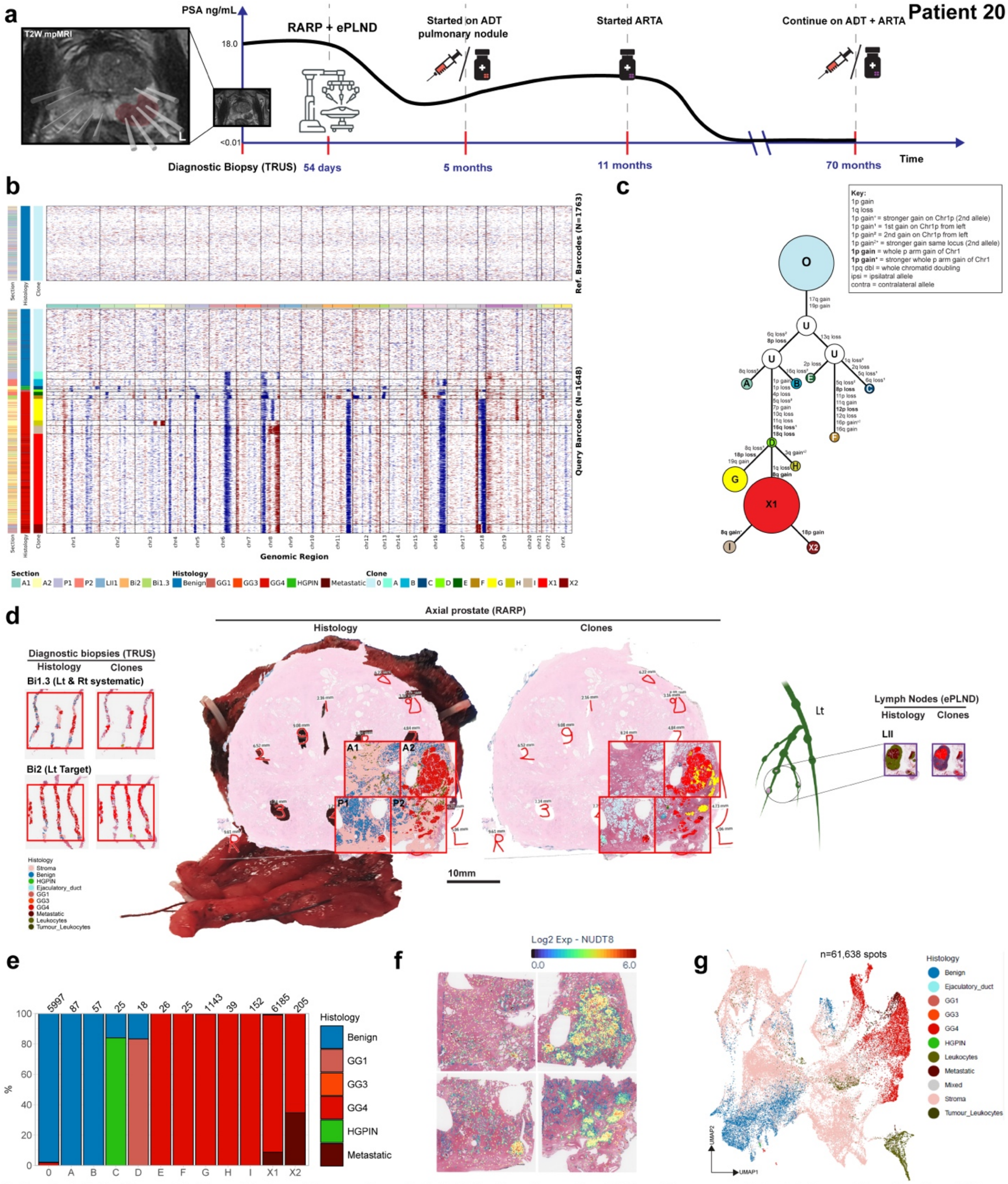



**Extended Data Figure 9. Clonal heirarchies and spatial distribution for patient 20. a**. Summary clinical data and timeline for pt20 (see **Supplementary Table 1**). **b**. SpaceMapX inferCNV heatmap showing clonal grouping of spots based on inferred CNA gains (red) and losses (blue). Clones are ordered from least to most complex. **c**. Clone tree representing relationship between clones. Assumptions are that, once acquired, a CNA is inherited by all daughter cells. Circle size proportional to number of spots, compressed above 50 spots; branch length increases with number of consensus CNAs (**see methods**). **d**. Visual overlay of all spots according to histology (left) and clones (right) for biopsies, prostatectomy and lymph node tissue. **e**. Distribution of clones across histological subtypes. Total spots per clone above column. **f**. Selected spatial expression plot. **g**. Non-spatial mRNA UMAP of all spots for pt20.

RARP = robot-assisted radical prostatectomy. ePLND = extended pelvic lymph node disection. TRUS = transurethral ultrasound biopsy of the prostate. ADT = androgen deprivation therapy. ARTA = androgen receptor targetting agent. GG = Gleason Grade Group. Bi = biopsy. A = anterior. M = middle. P = posterior. Chr = chromosome. LCI = left common iliac. LII = left internal iliac

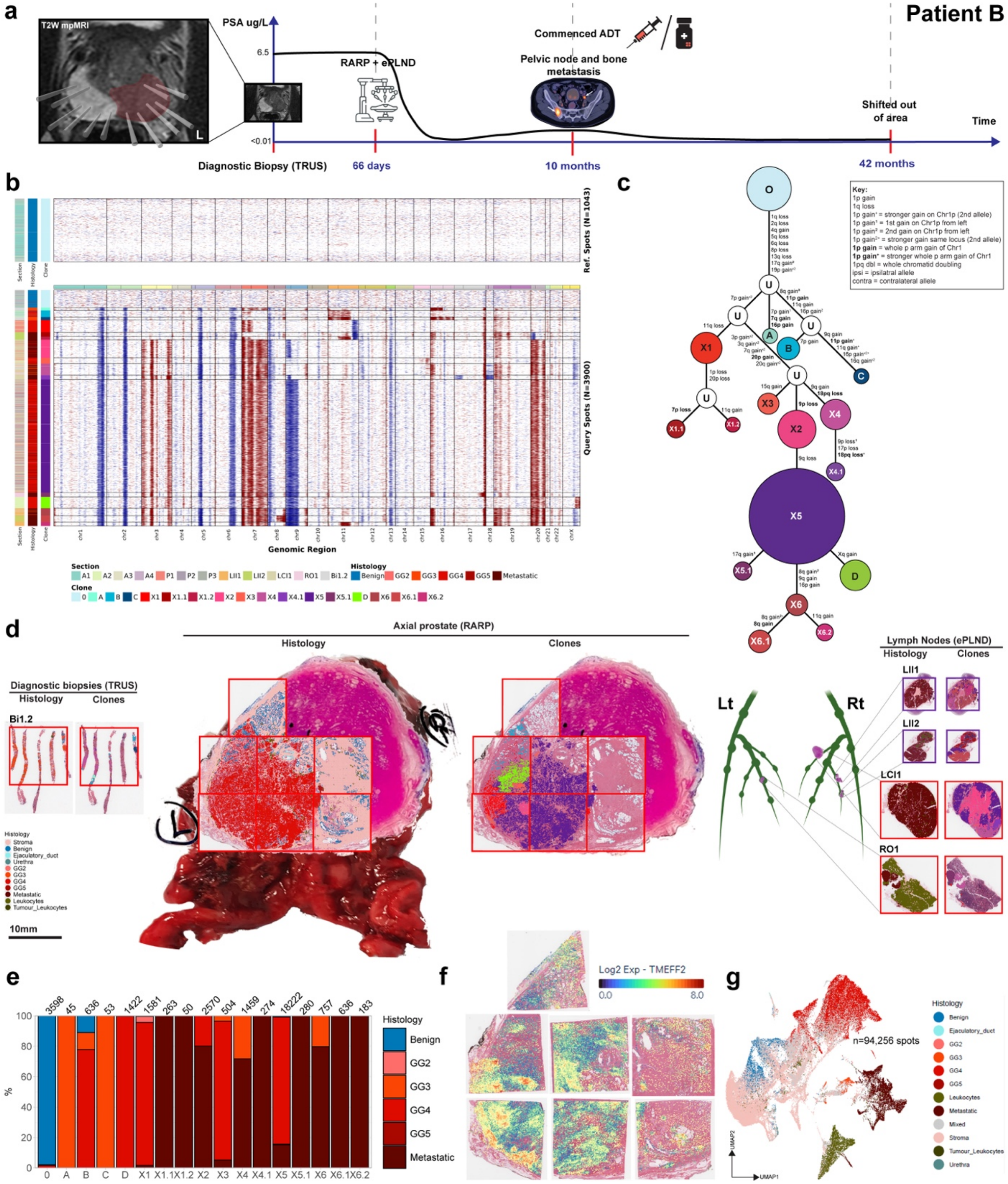


**Extended Data Figure 10. Clonal heirarchies and spatial distribution for patient B. a**. Summary clinical data and timeline for ptB (see **Supplementary Table 1**). **b**. SpaceMapX inferCNV heatmap showing clonal grouping of spots based on inferred CNA gains (red) and losses (blue). Clones are ordered from least to most complex. **c**. Clone tree representing relationship between clones. Assumptions are that, once acquired, a CNA is inherited by all daughter cells. Circle size proportional to number of spots, compressed above 50 spots; branch length increases with number of consensus CNAs (**see methods**). **d**. Visual overlay of all spots according to histology (left) and clones (right) for biopsies, prostatectomy and lymph node tissue. **e**. Distribution of clones across histological subtypes. Total spots per clone above column. **f**. Selected spatial expression plot. **g**. Non-spatial mRNA UMAP of all spots for ptB. RARP = robot-assisted radical prostatectomy. ePLND = extended pelvic lymph node disection. TRUS = transurethral ultrasound biopsy of the prostate. ADT = androgen deprivation therapy. GG = Gleason Grade Group. Bi = biopsy. A = anterior. P = posterior. Chr = chromosome. LCI = left common iliac. LII = left internal iliac. RO = right obturator.

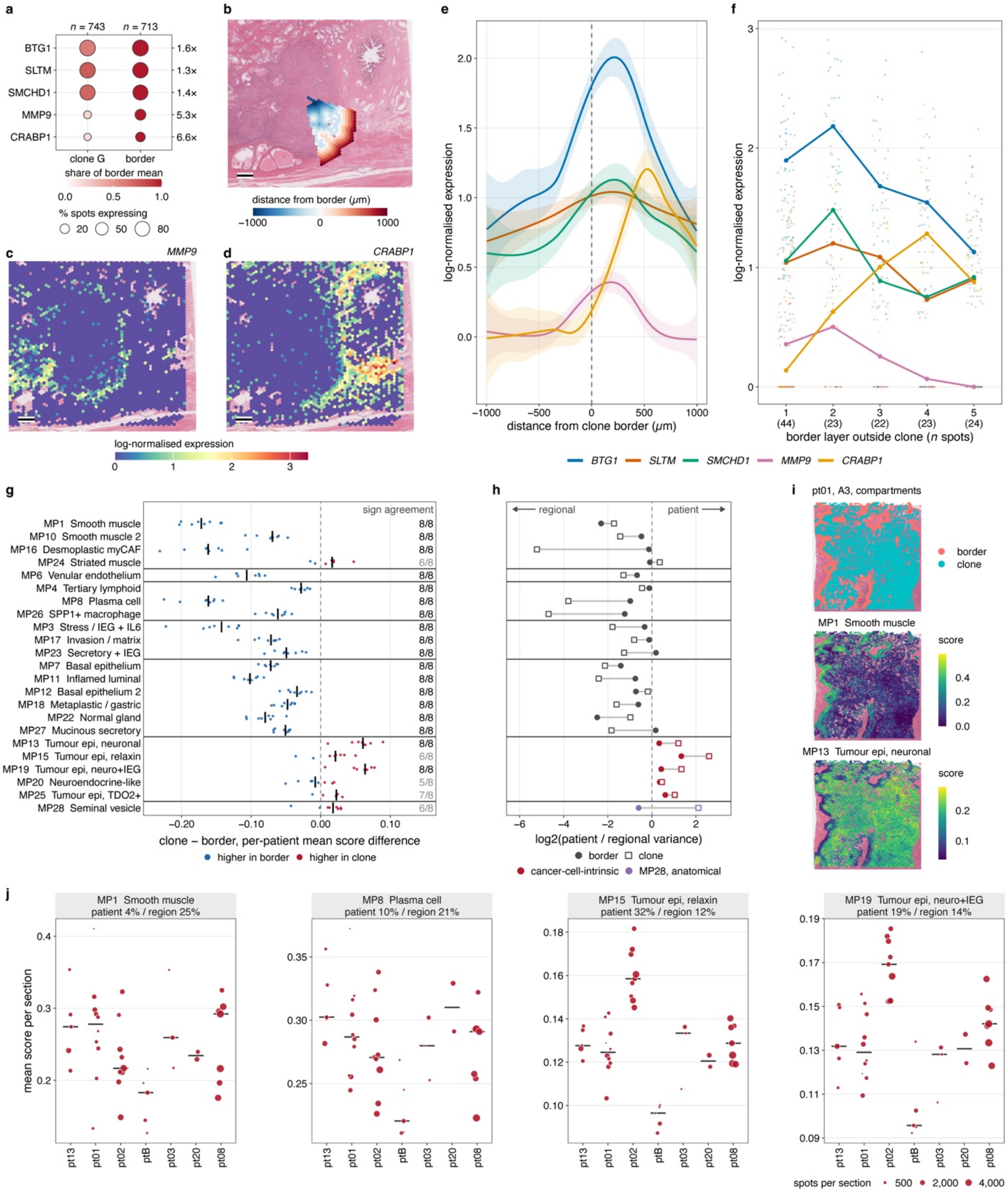


**Extended Data Fig. 11 | Gene expression across a metastasising-clone border, and meta-program variation by compartment, patient and region.** **a–f**, Section P2 of patient pt15, five manually curated genes. **a**, Clone G spots (n = 743) and the disjoint border spots outside it (n = 713). Fill, mean log-normalised expression relative to that gene's border mean (border = 1); area, percentage of spots with any count; right-hand labels, border to clone fold change. **b–d**, One field of view on H&E; scale bars, 500 $\mu$m. **b**, Radial distance from the clone G border within a 285 to 345 degree wedge; negative values lie inside the clone. Spots outside the wedge or beyond 1,000 $\mu$m are not drawn. **c**, **d**, MMP9 and CRABP1 on a shared scale; values above 3.3 are held at the maximum. **e**, Expression against radial distance ($n = 281$ spots). Lines, generalised additive model fits; bands, 95% confidence intervals; dashed line, the border. **f**, Expression by ring of border spots outside clone G in the same wedge, layer 1 innermost. Small points, spots; large points and lines, layer means; $n$, spots per layer. **g–j**, Meta-programs (MPs) from consensus NMF, 8 patients, 53 sections, 235,628 spots. **g**, Per-patient difference in mean UCell score, clone minus border compartment, for the 23 retained MPs. Points, patients (all 8 contribute at least 100 spots to each compartment); vertical tick, median; right, patients agreeing on the sign, grey when fewer than 8 of 8. Horizontal lines separate MP classes as in Fig. 3d. Two-sided sign test with Benjamini-Hochberg correction across the 23 MPs, $P = 0.00998$ for each of the 18 MPs with 8 of 8 agreement. **h**, Between-patient against between-section (regional) variance, each as a percentage of total variance, from *score ~ clone status + (1|patient) + (1|patient:section)* fitted per MP and compartment. 1 was added to each percentage before taking the ratio, because MP16 and MP26 have no between-patient variance in the clone compartment. Filled circles, border; open squares, clone; red, the five cancer-cell-intrinsic MPs; purple, MP28. The five cancer-cell-intrinsic MPs rank top five in both compartments, MP28 excluded ($P = 1/C(22,5) = 3.8 \times 10^{-5}$); the ranking agrees between compartments (Spearman $\rho = 0.63$, $P = 0.0014$). **i**, Section A3 of patient pt01 ($n = 9{,}609$ spots: 1,988 border, 7,621 clone): compartments, then UCell scores for MP1 and MP13 on H&E; each colour bar spans that map’s range. **j**, Mean MP score per section in border spots of the X clones, for the 41 sections with at least 100 such spots; points sized by spot number; horizontal bar, patient median. Titles give the share of total variance between patients and between sections within a patient, border compartment.

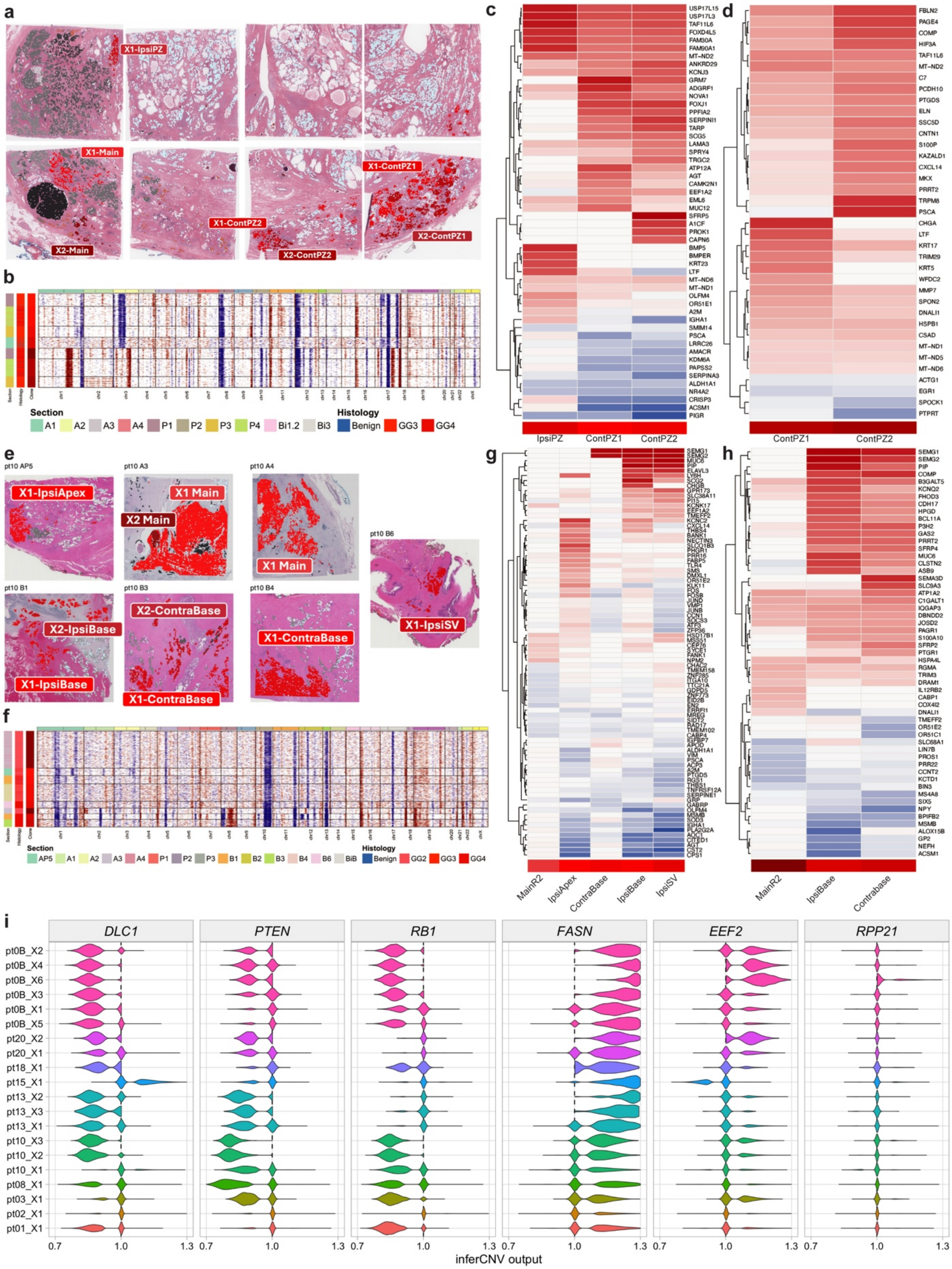



**Extended Data Figure 12. a.** Spatial image of patient 13 showing distinct X-clone locations suggestive of intraprostatic seeding (IPS). **b.** inferCNV heatmap showing shared CNAs across the different regions for X1 and X2. **c-d.** Top DEGs identfiied when comparing each IPS region to Main for X1 and X2 respectively. **e.** Spatial image of patient 10 showing regions suggesting intraprostatic seeding (IPS). **f.** inferCNV heatmap showing shared CNAs across the different regions for X1 and X2. **g-h.** Top DEGs identfiied when comparing each IPS region to to Main for X1 and X2 respectively. **i**. Individual gene inferrred copy number profile in the X clones of all ten patients for select genes of interest. RRP21, located at Chr6p, included as a diploid gene. ipsi = ipsilateral. cont = contralateral. PZ = peripheral zone.

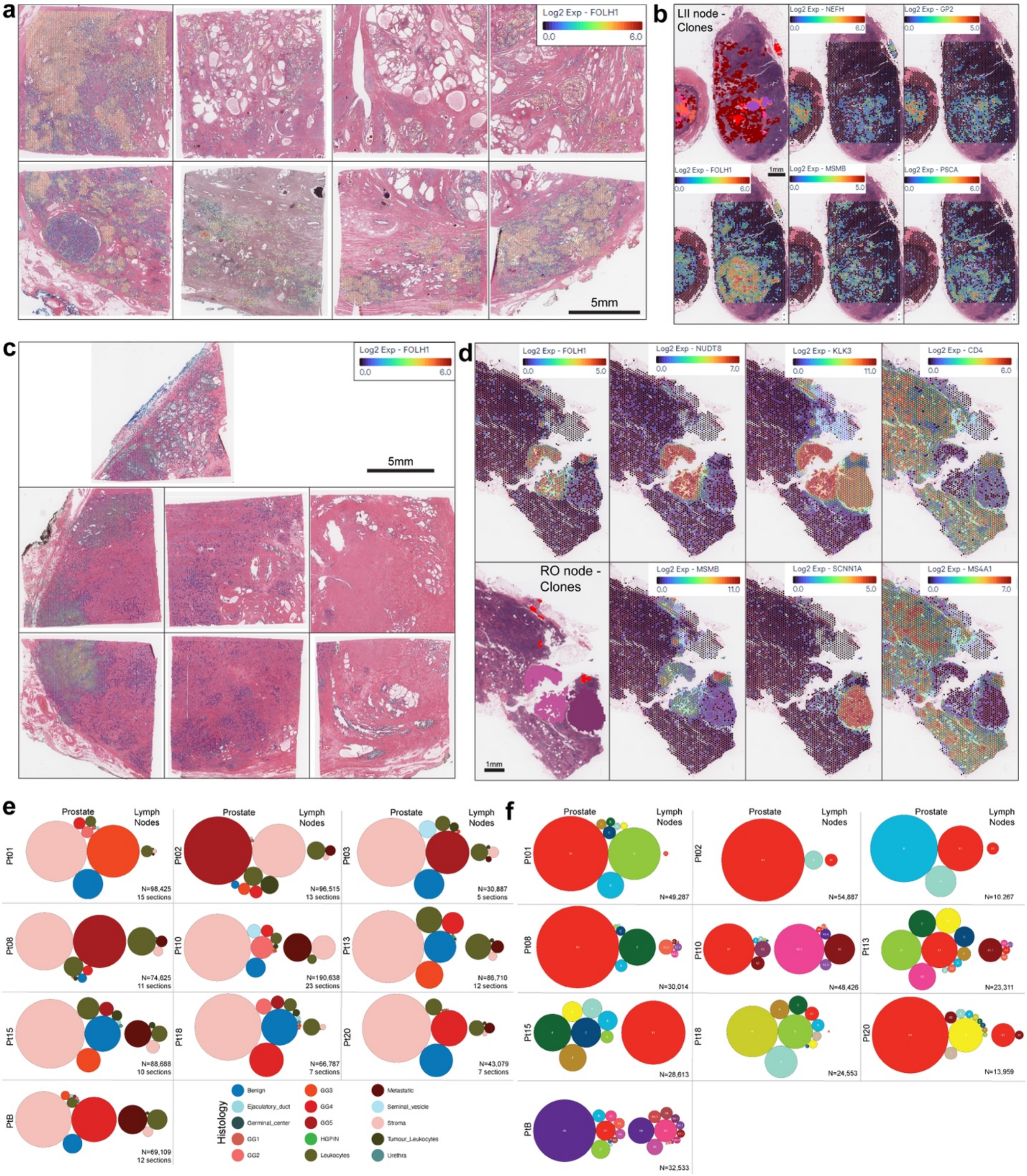


**Extended Data Figure 13. Differential expression of specific genes across clones and overall clone distribution. a**. Spatial overview of patient 13 primary prostate clones (top) and PSMA expression (lower). **b**. Polyclonal composition of LII lymph node alongside expression of PSMA and selected differentially expressed genes, showing differences between red primary clones X1 (and brown subclone X1.1), and orange X3 (and purple subclone X3.1). **c**. Spatial overview of patient B primary prostate clones (top) and PSMA expression (lower). **d.** Polyclonal composition of RO lymph node alognside expression of PSMA and selected genes. **e-f.** Relative histology and clonal composition respectively for all 10 patients, separated by primary and nodal locations.

GG = Gleason grade group. HGPIN = High grade prostatic intraepithelial neoplasia. Pt = patient. FOLH1 = folate hydrolase 1 (prostate specific membrance antigen; PSMA). LII = left internal iliac. RO = right obturator.
